# The development-specific genetic regulatory effects in chickens

**DOI:** 10.64898/2026.12.16.774511

**Authors:** Bingxing An, Jumei Zheng, Zhirui Yang, Peihao Liu, Zhengda Li, Di Zhu, Zhengxiao He, Xin Zeng, Dailu Guan, Houcheng Li, Mian Gong, Bingjin Lin, Zhuangbiao Zhang, Xinfeng Liu, Weijie Zheng, Tianhua Zhang, Dawei Liu, Fan Ying, Sen Li, Zhangyuan Pan, Pengju Zhao, Huanxian Cui, Qiao Wang, Li Liu, Qinghe Li, Maiqing Zheng, Huaijun Zhou, Xin Zhao, David E. MacHugh, Mogens Sandø Lund, Luc Janss, Bingjie Li, Richard P. M. A. Crooijmans, Jie Wen, Haihan Zhang, Yali Hou, Ranran Liu, Lingzhao Fang, Guiping Zhao

**Author notes:** These authors contributed equally (Bingxing An, Jumei Zheng, Zhirui Yang, Peihao Liu, Zhengda Li, Di Zhu). Corresponding authors: Guiping Zhao; Lingzhao Fang; Ranran Liu;, Yali Hou; Haihan Zhang. **Emails for all authors**: Bingxing An; Jumei Zheng; Zhirui Yang; Peihao Liu; Zhengda Li; Di Zhu; Zhengxiao He; Xin Zeng; Dailu Guan; Houcheng Li; Mian Gong; Bingjin Lin; Zhuangbiao Zhang; Xinfeng Liu; Weijie Zheng; Tianhua Zhang; Dawei Liu; Fan Ying; Sen Li; Zhangyuan Pan; Pengju Zhao; Huanxian Cui; Qiao Wang; Li Liu; Qinghe Li; Maiqing Zheng; Huaijun Zhou; Xin Zhao; David E. MacHugh; Mogens Sandø Lund; Luc Janss; Bingjie Li; Richard P. M. A. Crooijmans; Jie Wen; Haihan Zhang; Yali Hou; Ranran Liu; Lingzhao Fang; Guiping Zhao.

## Abstract

How the regulatory effects of genomic variants shift across development to influence complex and adaptive traits remains poorly understood. Here, we present Chicken developmental Genotype-Tissue Expression (Chicken-dGTEx) project, an integrative resource comprising 14,659 RNA-seq datasets and matched whole-genome sequencing from 942 commercial broilers across 16 primary tissues, three postnatal stages (days 1, 20, and 40), and balanced sexes, complemented by a single-nucleus transcriptomic atlas of 861,863 nuclei spanning 84 cell types. We uncover extensive developmental dynamics in genetic regulation of gene expression characterized by pronounced tissue, and sex specificity. Integrating these regulatory effects with genome-wide associations for 1,496 metabolites and 60 complex traits links early developmental regulation to phenotypic variation later in life. Comparisons with indigenous chicken populations further implicate development-dependent regulatory variants in the effects of intensive artificial selection during modern broiler breeding, while cross-species analyses suggest conserved vertebrate regulatory mechanisms. Together, Chicken-dGTEx provides a valuable resource for investigating developmental genetic regulation, complex traits, and artificial selection, and comparative biology.

## Introduction

Genomic variation contributes to complex and adaptive traits largely by regulating gene expression and other molecular phenotypes across humans and livestock^1–8^. However, the phenotypic consequences of a particular genomic variant may depend on when and where its regulatory effects occur, as these effects are not static but can vary across biological and environmental contexts including tissues, cell types, and developmental stages^9–15^. Development is a critical dimension because shifts in cell composition, organ maturation, and systemic physiology can reshape regulatory effects and their downstream consequences. For instance, regulatory variants acting early in development may influence phenotypes that emerge much later in life, while age-dependent reversals in genetic effects may reveal trade-offs between early- and late-life fitness, as demonstrated for survival in mice^16^. Mapping these developmental dynamics is therefore essential for elucidating the developmental origins of complex traits, disease susceptibility, and phenotypic adaptation, advancing both precision medicine and precision agriculture^17^ Although developmental Genotype-Tissue Expression (dGTEx) initiatives and other related efforts in humans and non-human primates and other related efforts have begun charting development-specific gene regulation^18–22^, comprehensive profiling remains challenging in these species duo to limited sample availability across developmental stages, tissues, and balanced sexes, as well as environmental, lifestyle, and health confounding that are hard to control.

As a major source of animal protein supporting global food security and an established model of vertebrate development, chicken (*Gallus gallus domesticus*) offers offers distinct advantages for linking fundamental developmental biology to agricultural breeding and comparative biology^23–25^. Unlike conventional mammalian models or observational human cohorts, chickens allow controlled sampling across well-defined developmental windows and sexes, while domestication and intensive selection have produced dramatic phenotypic divergence^17,26^, exemplified by modern broilers reaching roughly four-fold the body mass of wild Red Junglefowl (RJF) by day 55^27^. Existing resources, including the ChickenGTEx pilot^5^, have characterized regulatory effects across tissues and sexes^13,28^. Nevertheless, key gaps remain: prior resources have largely lacked dense sampling across early post-hatch developmental stages and comprehensive joint stratification across developmental stages, tissues, and balanced sexes under standardized conditions. Analytically, how these regulatory effects vary across developmental trajectories, shape later-life complex traits, relate to selection-driven divergence, and align with human complex trait genetics remains poorly understood.

To address these limitations, here we present the Chicken-dGTEx project as an integrated resource for investigating developmental gene regulation and its contribution to later-life complex traits and artificial selection (**Fig**. 1; **Supplementary Fig**. 1). We generated 14,659 RNA-sequencing (RNA-seq) datasets from 942 commercial broilers (white-feather broilers, WFB) raised under a standardized condition across 16 tissues, three key post-hatch stages (days 1, 20 and 40), and balanced sexes, paired with whole-genome sequencing (WGS, 16×) data, rich metadata and a complementary single-nucleus RNA-seq atlas of 861,863 nuclei spanning 84 cell types. These stages capture the metabolic transition from yolk dependence to exogenous feeding at day 1^29^, rapid somatic growth and organ maturation at day 20^30^, and substantial skeletal muscle accretion near market weight at day 40^31^. Leveraging these integrated datasets, we systematically mapped *cis*-regulatory effects of 11,253,170 genomic variants on gene expression across 96 stage-tissue-sex contexts, and characterized developmentally responsive expression quantitative trait loci (dreQTL), tissue pleiotropy (i.e., tissue-sharing patterns of regulatory effects), and sex-biased trajectories. We further integrated these regulatory maps with genome-wide associations (GWAS) for 1,496 metabolites (*n* = 649) and 60 later-life complex traits (including 28 longitudinal traits) in 23,123 chickens to identify trait-associated loci colocalizing with development-specific regulatory signals. Comparing multi-tissue regulatory effects against an indigenous chicken breed (Xiangjia Black chickens, XJB)^13^ enabled us to examine how developmental regulatory dynamics relate to genomic differentiation accompanying intensive broiler breeding. Finally, cross-species analyses evaluated the relevance of chicken regulatory annotations to human complex traits and diseases. All raw and processed data are freely accessible through the Chicken-dGTEx web portal (https://chickendgtex.farmgtex.org), offering an open platform to study developmental gene regulation, complex trait architecture, responses to artificial selection, and comparative biology.

**Fig. 1.**
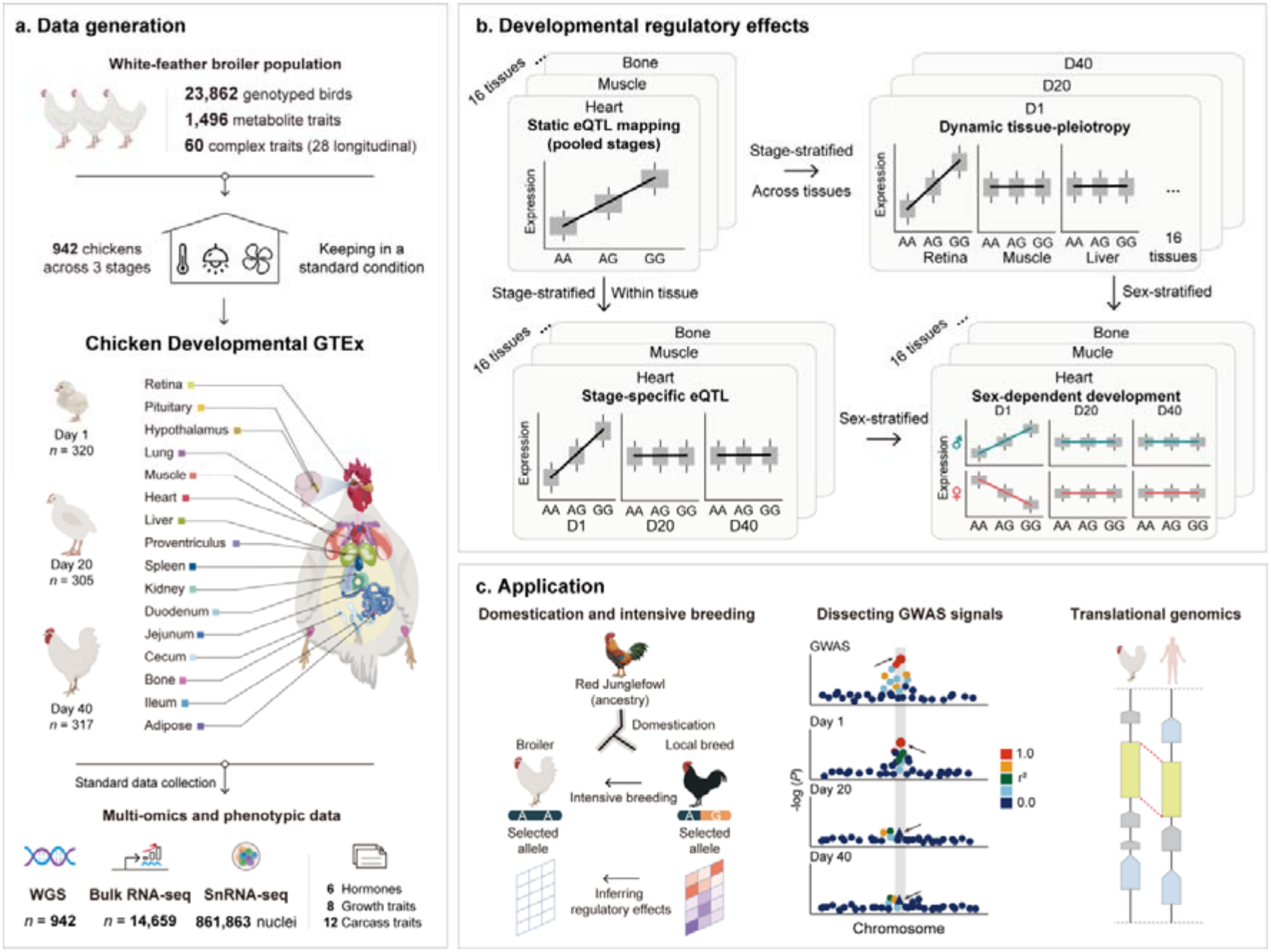
| Overview of the Chicken-dGTEx. **a,** Data generation. Samples were collected from a breeding cohort of 23,772 genotyped chickens, characterized by 1,556 traits, including 1,496 metabolites and 60 complex traits (28 of which were longitudinal). Bulk RNA-sequencing (RNA-seq) generated 14,659 datasets across 16 tissues and three developmental stages: postnatal days 1, 20, and 40. All samples from 942 commercial broilers with matched whole-genome sequencing and phenotypic metadata for genetic analyses. A complementary single-nucleus RNA-seq atlas comprised 861,863 nuclei spanning 84 cell types after quality control. **b**, Characterization of developmental regulatory effects across 96 tissue-stage-sex contexts (16 tissues × three stages × two sexes). For a SNP, tissue specificity of eQTL effects assessed across 16 tissues, with developmental stages and sexes pooled within each tissue. Stage-specificity assessed within each tissue by stratifying D1, D20 and D40, yielding 48 tissue-stage contexts. Developmental changes in tissue pleiotropy assessed by tracking the same SNP-gene pair across tissues and stages. Tissue pleiotropy is defined as the number of tissues with a detected eQTL effect. Sex-stratified analyses across 96 tissue-stage-sex contexts to compare stage specificity and developmental changes in tissue pleiotropy between females and males. Expression values and effect patterns are schematic. **c**, Applications to artificial selection, complex traits and comparative genomics. Cross-population comparisons, incorporating a 32-tissue eQTL atlas from 280 indigenous chickens, investigated regulatory variation associated with artificial selection. Integration with genome-wide association studies (GWAS) of 1,556 traits (from breeding cohort) identified developmental contexts in which regulatory and trait-association signals colocalized. Cross-species analyses assessed the relevance of chicken regulatory annotations to human complex traits and diseases.

## Result

### Gene expression, cellular and genetic landscapes of Chicken-dGTEx

To establish a biological foundation for mapping genetic effects on gene expression, we first characterized developmental changes in gene expression, phenotypic traits, and tissue cellular composition across developmental stages and between sexes. The D1 samples clustered separately from those of the two later post-hatch stages (**Supplementary Fig**. 2), indicating a pronounced transcriptional shift after the first post-hatch day. These molecular changes were accompanied by pronounced phenotypic shifts, including increasing muscle mass and decreasing relative organ weights from D1 to D40 (**Fig.** 2a; **Supplementary Tables** 1-5). We also observed sex-dependent patterns in phenotypic traits including circulating hormone levels. Specifically, males exhibited greater feed intake and body growth than females, alongside apparent digestibility of crude protein (ADCP), insulin (INS) and corticosterone (CORT) shifted from female-biased at D20 to male-biased at D40^32^ (**Fig.** 2b; **Supplementary Fig**. 3).

**Fig. 2.**
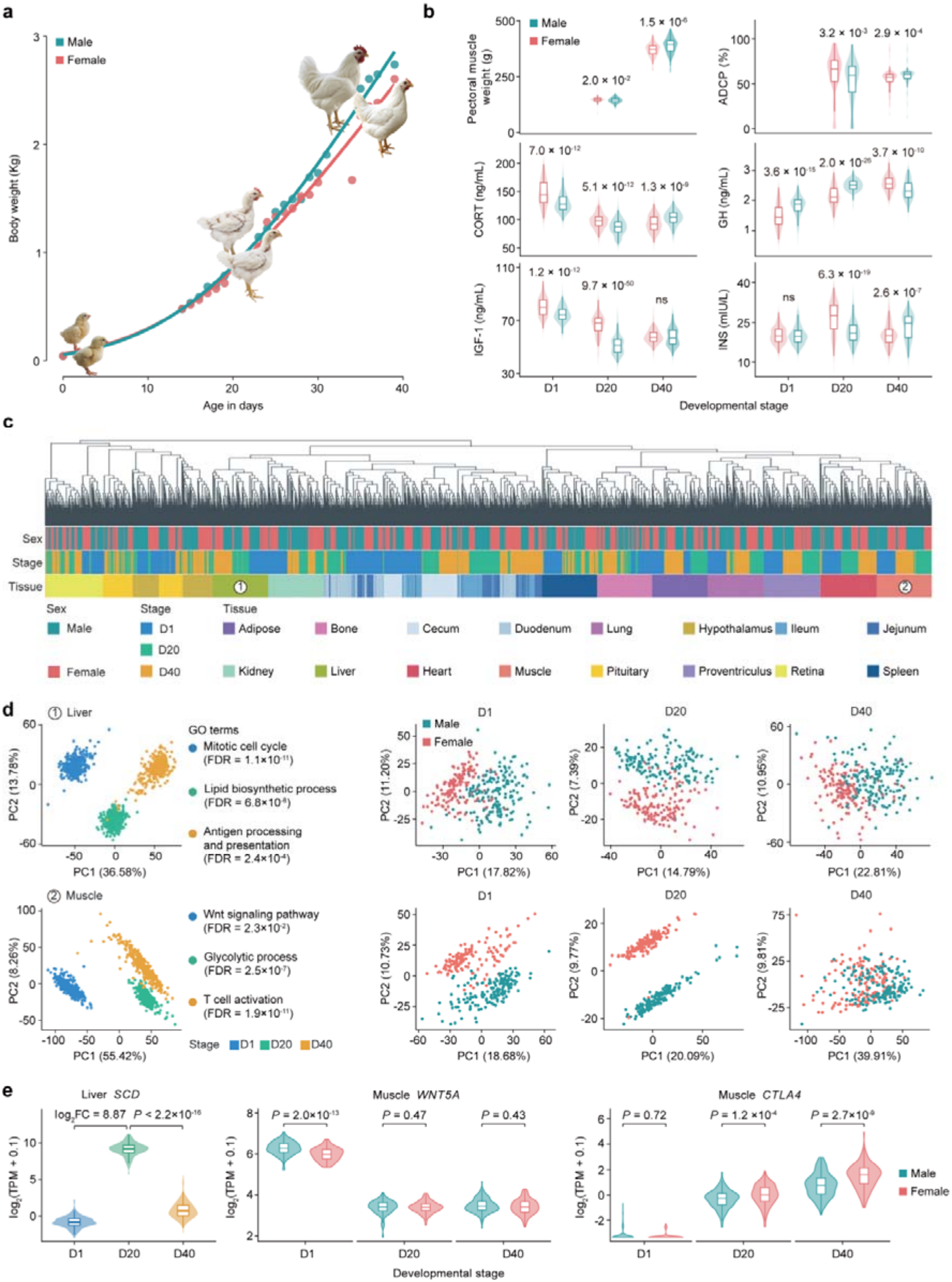
| Dynamic gene expression and cellular landscape. **a,** Stage- and sex-stratified body weight distribution of 942 individuals. **b**, Stage- and sex-stratified metadata distribution of 942 individuals, including pectoral muscle weight, apparent digestibility of crude protein (ADCP), and corticosterone (CORT), growth hormone (GH), insulin-like growth factor 1 (IGF-1), and insulin (INS). Box plots indicate medians, interquartile ranges (IQR) and whiskers extending to the most extreme values within 1.5 × IQR. FDR-adjusted *P*-values from two-sided Wilcoxon rank-sum tests are shown. **c**, Hierarchical clustering of 14,659 RNA-seq samples based on gene expression values (quantified as TPM) of 5,000 genes with the highest expression variance (measured by standard deviation), annotated by tissue type, developmental stage and sex. **d**, Principal component analysis (PCA) for gene-expression profiles of liver and muscle. PCA was performed for each tissues using all samples and stage-separately samples. **e**, Examples of stage-specific gene *SCD* in liver, and stage-specific gene as well as sex-biased gene *WNT5A* and *CTLA4* in muscle. Values indicate log_2_(fold change) and *P* value from a Wilcoxon rank-sum test comparing expression between stages and sexes.

Following stringent quality control (**Methods**), we retained 14,659 RNA-seq samples from 942 broilers for downstream analysis. Across tissues, a median of 23,962 genes (93.5% of all genes annotated in the GRCg7b reference genome) were expressed, using a threshold of transcripts per million (TPM) > 0.1 (**Supplementary Fig**. 4; **Supplementary Table** 6). Principal component analysis (PCA) of all samples revealed distinct tissue- and development-dependent patterns of gene expression (**Fig**. 2c; **Extended Fig. 1a-c**; **Supplementary Fig**. 5). Consistently, variance partitioning showed tissue identity was the predominant source of gene expression variation (55.8%), followed by developmental stage (3.8%) and individual identity (2.0%) (**Extended Fig. 1d**). We next identified tissue-specific genes (TSGs) separately at each developmental stage, defining them as genes with significantly higher expression in a given tissue than in the remaining tissues. The proportion of TSGs over all expressed genes varied across tissues and developmental stages (**Supplementary Fig**. 6a). These development-dependent TSGs were significantly enriched in distinct biological processes, suggesting developmental changes in tissue-specific transcriptional programs. For example, retina-specific genes were significantly enriched for *Microtubule-based processes* at D1^33^, *Wnt signalling* at D20, and *Growth regulation* at D40 (**Supplementary Fig**. 6b). Similarly, cecum-specific genes were enriched for *Response to bacterium* at D1, *Defense response* at D20^34^, and *Cell cycle process* at D40 (**Supplementary Fig**. 7). In addition, we identified 124 genes with high developmental variation but relatively low tissue variation, including genes with known functions in aldehyde detoxification (*ALDH2*^35^) and the regulation of inflammation and insulin sensitivity (*FNDC4*)^36^. (**Supplementary Figs**. 8-9). Within individual tissues, developmental stages and sex were also clearly separated by PCA, with stage-specific genes enriched in distinct biological processes (**Fig**. 2d; **Extended Fig. 1e-f**). For example, *SCD* with upregulated expression at D20 in liver, was involved in lipid biosynthesis^37^. *WNT5A* with male-upregulated gene expression at D1 in muscle was involved in Wnt signalling^38^, while *CTLA4* with female-upregulated expression at D20 and D40 in muscle was engaged in T cell regulation^39^, respectively (**Fig**. 2e). We further found that the expression pattern of sex-biased genes (sbGenes) varied across developmental stages, with greater developmental variation among autosomal genes than among Z-linked genes (**Supplementary Fig**. 10). For instance, in neural tissues, the functional enrichment of sbGenes changed markedly during development. At D1, enriched pathways were shared between sexes, whereas by D40, male-biased genes were significantly enriched for *Synaptic and Wnt signalling pathways*, while female-biased genes were enriched for *Projection neuron differentiation* (**Supplementary Fig**. 11).

To investigate developmental changes in tissue cellular composition, we employed a cell-type deconvolution method, MuSiC^40^, to estimate the cell type faction for all bulk RNA-seq samples using the tissue- and stage-matched single-nucleus RNA-sequencing atlas comprising 861,863 nuclei across 84 annotated cell types (**Extended Fig. 2a-c; Supplementary Figs.** 12-13; **Supplementary Tables** 7-11). We observed substantial developmental changes in estimated cell-type proportions, with samples clustering by cell lineage (**Extended Fig. 2c-d**; **Supplementary Fig.** 14). For example, the estimated proportion of enteric T cells increased during development, consistent with the maturation of gut-associated immunity^41,42^. In contrast, the estimated proportion of muscle stem cells (MuSC) declined with age, consistent with the reduction in satellite-cell frequency accompanying postnatal myofiber hypertrophy^43^ (**Extended Fig. 2e**).

Regarding genomic variation, we identified a total of 14,382,828 single-nucleotide polymorphisms (SNPs), of which 11,253,170 common autosomal variants (minor allele frequency, MAF > 1%) were retained for downstream gene expression quantitative trait loci (eQTL) analyses (**Extended Fig. 3a-c**; **Supplementary Fig**. 15; **Supplementary Table** 12). These variants were distributed across the genome and overlapped previously annotated genomic features and regulatory elements (**Extended Fig. 3d-e**). Linkage disequilibrium (LD) decayed within approximately 1.4 kb (*r*^2^ < 0.2). We identified 725,472 LD blocks, with a median size of 189 bp (**Extended Fig. 3f-h**). MAF distributions and LD decay profiles were comparable across developmental stages and sexes (**Extended Fig. 2i-j**), supporting the use of these groups for subsequent comparisons of genetic regulatory effects. Together, these analyses establish the transcriptomic, cellular and genetic foundations of Chicken-dGTEx for investigating context-dependent genetic regulation across developmental stages, tissues and sexes.

### Development-dependent genetic regulation of gene expression

To establish a reference map of genetic effects on gene expression, we first performed static *cis*-eQTL mapping by pooling samples across developmental stages. We identified an average of 14,279 *cis*-eGenes across tissues, representing 91.0% of all 15,697 tested genes (**Supplementary Fig.** 16). Compared with the pilot ChickenGTEx^5^, the substantially expanded sample size improved the power and resolution of *cis*-eQTL mapping, enabling the detection of more eGenes and multiple independent regulatory signals (**Fig**. 3a). Specifically, 60.2% of *cis*-eGenes on average harbored multiple independent *cis*-eQTL signals, compared with 10.5% in the pilot study. The mean number of independent signals per *cis*-eGene increased from 1.1 to 1.9, while the mean number of single-variant credible sets detected by fine-mapping analysis increased from 532 to 2,906 (**Extended Fig. 4a-g**; **Supplementary Figs.** 17-18; **Supplementary Table** 13; **Supplementary Note**). To independently assess the reliability of our *cis*-eQTL results, we performed allele-specific expression (ASE) analysis. ASE effect estimates for 210,288 SNPs were strongly correlated with the *cis*-eQTL effect estimates in the matched tissues (Spearman’s ρ = 0.85), providing independent support for the robustness of the eQTL mapped regulatory effects (**Extended Fig. 4h**).

**Fig. 3.**
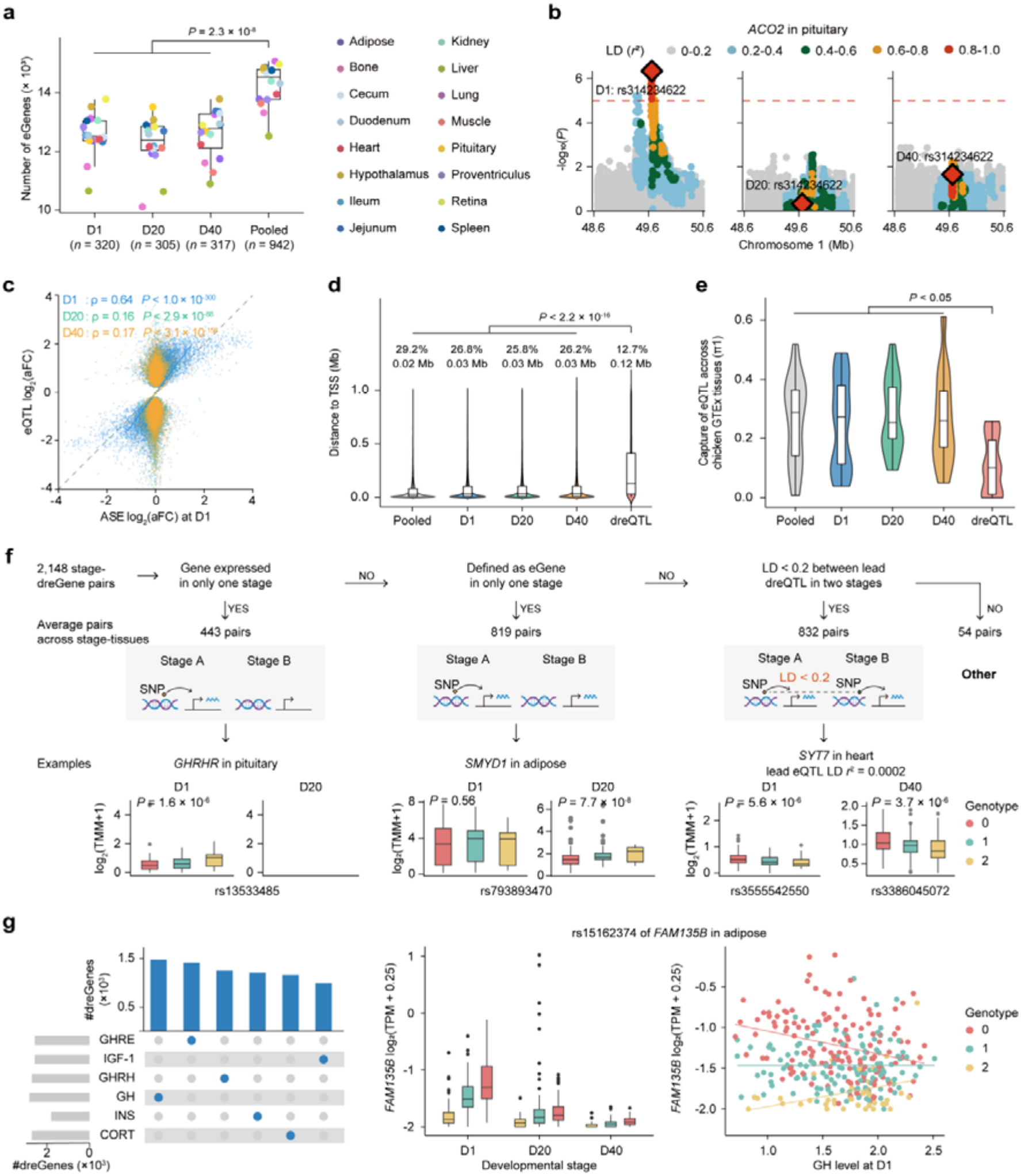
| Development responsive eQTL (dreQTL) mapping. **a**, Comparison of the number of eGenes and mean *cis*-h^2^ among static eQTL (gray), D1-eQTL (blue), D20-eQTL (green), and D40-eQTL (orange). **b**, Associations of dreQTL (rs314234622) with pituitary *ACO2*. **c**, Spearman’s ρ of effect sizes (aFC in log_2_ scale) between *cis*-eQTL and ASE at matched loci in 16 tissues. **d**, Distance between each eQTL lead variant and the TSS of its eGene. Median distances and the percentage located less than 10 kb from the TSS are shown above the plots. Total number of lead eQTL is 251,153 (static), 248,737 (D1), 245,860 (D20), 248,957 (D40) and 51,572 (dreQTL). **e**, Capture of context-specific eQTL in 16 ChickenGTEx tissues using the π1 statistic (higher values indicate greater sharing). Each point represents comparison with one GTEx tissue. *P*-values were derived from paired Wilcoxon tests. **f**, The overall tissue-sharing pattern of five context-specific eQTL types at local false sign rate (LFSR) < 5% obtained by mashr (v0.2.79). **f**, Pipeline for classifying different stage-eGene pairs in each stage, including expression-specific dreGene pairs, activation-specific dreGene pairs, and dreQTL-specific pairs. The two-sided P value of SNPs was calculated by the linear mixed regression model. LD means linkage disequilibrium. Boxes show the interquartile range (IQR), centre lines indicate medians, and whiskers extend to the most extreme values within 1.5 × IQR. **g**, UpSetR plot depicting the number of dreGenes mediated by the six hormones. Middle panel is an example of a dreGene for *FAM135B* in adipose, mediated by the growth hormone (GH) levels. The three colors represent the distinct genotypes of the top SNP (rs15162374). In the box plot, the center line represents the median, the box bounds represent the 25th and 75th percentiles, and the whiskers indicate 1.5 × the interquartile range.

We next investigated whether genetic regulatory effects changed during postnatal development. Genotype-by-development interaction analysis revealed significant interactions for 15.2% (2,387) of the 15,697 genes tested (**Supplementary Fig**. 19). To further characterize these developmental changes, we performed stage-stratified *cis*-eQTL mapping and applied mashr (v0.2.79)^44^ to identify developmentally responsive eQTL (dreQTL; **Extended Fig. 5a**; **Supplementary Figs**. 20-21). We identified 51,572 dreQTL (averaging 3,223 dreGene per tissue), with detectable regulatory effects restricted to a single developmental stage (**Extended Fig. 5b-c**; **Supplementary Fig**. 22; **Methods**). For example, rs314234622 showed a significant *cis*-eQTL association with *ACO2* expression in the pituitary at D1, but not at D20 or D40 (**Fig**. 3b). In addition, the estimated effects of dreQTL showed stronger correlations with ASE estimates from the corresponding developmental stage (Spearman’s ρ = 0.64) than from mismatched with stages (Spearman’s ρ = 0.15-0.17; *P* = 3.1 × 10^-5^), providing additional support for their developmental specificity (**Fig**. 3c; **Extended Fig. 5d**; **Supplementary Figs**. 23-27).

Compared with static eQTL, dreQTL had lower mean *cis*-heritability (*cis*-h^2^) and were located farther from their target genes’ transcription start sites (TSS) of their target genes. Their median distance from the TSS was 120 kb, compared with 20 kb and 30 kb for static and stage-stratified eQTL (both *P* < 2.2 × 10^-16^; **Fig**. 3d). dreQTL also tended to be closer to previously annotated enhancers^5,45^, showed weaker evolutionary constraint, and were less frequently replicated in the pilot phase of ChickenGTEx (**Fig**. 3e; **Extended Fig. 5e-f**). Their apparent stage specificity was unlikely to be explained by differences in allele frequency or LD structure, as MAFs and LD scores of detected dreQTL were highly correlated across D1, D20 and D40 (minimum Spearman’s ρ = 0.96; **Supplementary Fig**. 28).

We next examined the extent to which developmental differences in gene regulation reflected changes in gene expression or the underlying regulatory variants (**Fig**. 3f; **Supplementary Table** 14). Comparisons of dreGenes between developmental stages revealed three patterns. Across stage-tissue contexts, first, average of 443 genes exhibited **Stage-specific-expression**, being expressed exclusively at one of the stages, as exemplified by *GHRHR* in the pituitary between D1 and D20. Second, an average of 819 dreGene showed **Stage-specific-eGene-activity**, being expressed at both stages but showing detectable genetic regulatory effects at only one stage, as observed for *SMYD1* in the adipose between D1 and D20. Third, an average of 832 dreQTL were **Independent-dreQTL,** being shared eGenes whose lead variants differed between stages and were weakly linked (LD *r*^2^ < 0.2), as exemplified by *SYT7* in the heart at D1 and D40 (LD = 2.0 × 10^-4^). Compared with the **Stage-specific-expression**, dreQTL in the **Stage-specific-eGene-activity** and **Independent-dreQTL** groups generally showed greater enrichment in enhancer and transcription-associated chromatin states, particularly strong active enhancers (EnhA) (**Supplementary Table** 15). Together, these patterns indicate that developmental changes in genetic regulation cannot be explained solely by changes in gene expression or expression detectability (**Extended Fig. 5g-h**).

To investigate potential mechanisms underlying developmental regulatory effects, we performed mediation analyses incorporating estimated cell-type proportions, transcription factors (TFs), co-expression modules and the levels of six growth-related hormones: GH, insulin-like growth factor 1 (IGF-1), GHRE, growth hormone-releasing hormone (GHRH), CORT, and INS. In total, among all dreQTL pairs tested for mediation, 12,080 (23.4%) showed statistically significant indirect associations with at least one candidate mediator, based on the average causal mediation effect (ACME *P* < 0.05)^46^. Hormones accounted for the largest proportion of these mediation signals (87.4%), followed by co-expression modules (6.4%), TFs (4.1%) and cell types (2.2%) (**Supplementary Figs**. 29-30). Hormone-associated mediation signals also varied across developmental stages. The proportion of significant mediation signals attributed to INS decreased from 16.2% at D1 and 12.9% at D20 to 0.4% at D40, potentially reflecting the proposed age-related decline in insulin sensitivity during post-hatch development^47^ (**Supplementary Fig**. 31). GH-only mediation predominated, as exemplified by a dreQTL associated with *ACVRIC* expression in muscle showed a GH-associated mediation signal at D40, which suppress adipose lipolysis and promote energy storage in mice^48^ (**Fig**. 3g).

### Tissue-specific regulatory effects and their dynamic changes during development

To characterize the extent to which genetic regulatory effects are shared across tissues, we compared eQTL results between pairs of tissues and classified their sharing patterns into seven categories: (1) **Specific-expression**, where a gene was expressed in only one of the two tissues; (2) **Specific**-**eGene-activity**, where a gene was expressed in both tissues but detected as a eGene in only one; (3) **Independent-eQTL**, where lead variants associated with the same eGene were weakly correlated between tissues (LD < 0.2); (4) **Other**, where the lead variants showed intermediate LD (0.2 ≤ LD ≤ 0.8). These lead variants were highly correlated (LD > 0.8) were further divided into three classes according to their direction and magnitude of effect sizes between tissues: (5) **Opposite**, where eQTL had opposite effect directions between tissues; (6) **Heterogeneous**, where eQTL had concordant effect directions, but their 95% confidence intervals did not overlap; and (7) **Homogeneous**, where the 95% confidence intervals overlapped. Overall, dreQTL exhibited greater tissue specificity than static eQTL (**Supplementary Fig.** 32). Compared with static eQTL, dreQTL showed higher proportions of **Specific-eGene-activity** (71.3% versus 5.7%) and **Specific-expression** (14.3% versus 6.9%), but a lower proportion of eQTL independence (0.02% versus 38.3%) (**Extended Fig. 6**; **Supplementary Table** 16). These patterns indicate that developmental regulatory effects are more frequently restricted to particular tissues or exhibit tissue-dependent effect sizes. Compared with the **Specific-expression** group, dreGene in **Specific-eGene-activity and Independent-eQTL** group were significantly enriched in TSS-proximal transcribed regions and enhancers (especially EnhA) across tissue, suggesting contributions from both transcriptional and post-transcriptional regulation to tissue-dependent genetic effects (**Supplementary Table** 17).

We next investigated how the extent of tissue sharing of regulatory effects, hereafter referred to as **tissue pleiotropy**, changed across postnatal development. Among the D1-D20 and D20-D40 comparisons, 13,561 (3.1%) and 13,149 (3.0%) lead *cis*-eQTL, respectively, were detected in at least one tissue at both developmental stages. Of these, tissue pleiotropy changed between stages for 51.7% and 49.7% of lead *cis*-eQTL, respectively (**Fig**. 4a). For example, the lead variant rs3384938520 was associated with *LRTOMT* expression in 9 tissues at D1 and 14 tissues at D20. The mouse orthologue of *LRTOMT*, implicated in auditory mechanotransduction^49^, showed increasingly pituitary-biased expression at D20 before becoming more broadly expressed across tissues at D40 (**Supplementary Fig**. 33a-b). To characterize these developmental changes across all three stages, we focused on 4,272 eQTL-eGene pairs detected in at least one tissue at all three stages. Based on changes in tissue pleiotropy across the three stages, these pairs followed five developmental trajectories: **stable** (1,889; 44.2%), **increasing** (780; 18.3%), **decreasing** (688; 16.1%), **decreasing then increasing** (523; 12.2%), and **increasing then decreasing** (392; 9.2%). Representative examples for the stable trajectory included *HSD3B7*, involved in bile acid biosynthesis^8^; *VEZT*, involved in cell-cell adhesion^50^, for the increasing trajectory; *CYP11A1*, involved in steroidogenesis, for the decreasing trajectory; *KDM5A*, associated with chicken adipose composition and H3K4 demethylation, for the decreasing-then-increasing trajectory^51^; and *CDK14*, involved in Wnt signalling^52^, for the increasing-then-decreasing trajectory (**Supplementary Fig**. 33c).

**Fig. 4.**
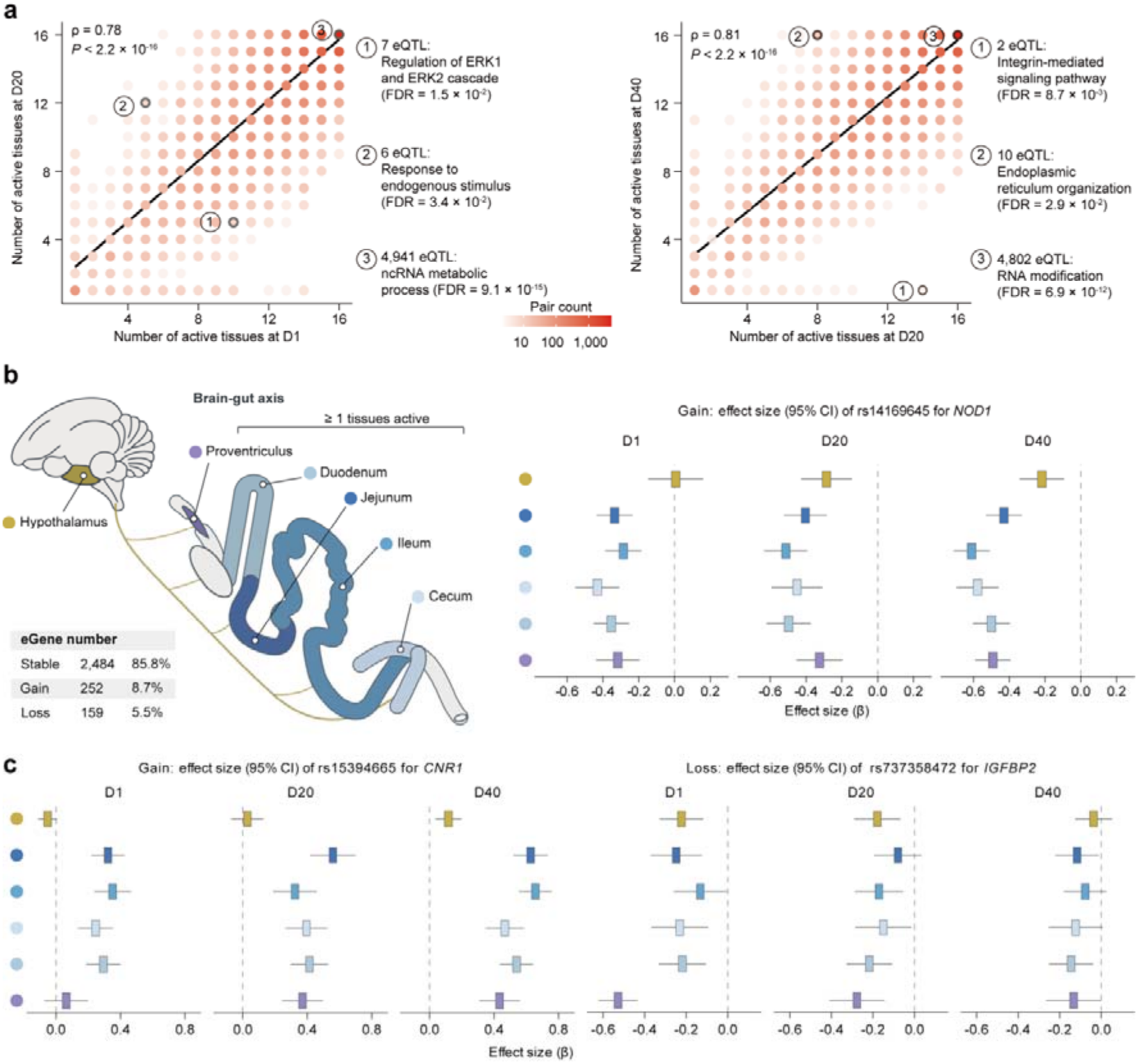
| Dynamic tissue pleiotropic pattern of regulatory effects. **a,** Comparison of tissue pleiotropy for the same eQTL-eGene pairs between D1 and D20 (left) and D20 and D40 (right). Tissue pleiotropy is defined as the number of tissues in which a pair is active (mashr (v0.2.79) local false sign rate (LFSR) < 0.05). Color intensity indicates the number of pairs at each coordinate. Spearman correlation (ρ) and two-sided *P*-values are shown. Gene Ontology (GO) enrichment results are shown for genes associated with pairs at three selected coordinates per comparison, representing decreased (□), increased (□) or consistently maximal tissue pleiotropy (16 tissues,□). **b,c,** Schematic view of brain-gut axis (right), including the number and proportion of three groups (stable, gain, and loss) eGene. Examples of effect size of rs14169645 for *NOD1*, rs15394665 for *CNR1*, and rs737358472 for *IGFBP2* across tissues of brain-gut axis. Colored squares represent estimated eQTL effect sizes (β), and horizontal lines indicate 95% confidence intervals. Colors denote tissues, and the vertical gray dashed line line marks β = 0.

We further focused on developmental changes in tissue pleiotropy among genes associated with seven key physiological axes: brain-gut (hypothalamus-digestive tract), liver-fat, gut-liver, gut-muscle, gut-lung, somatotropic (hypothalamus-pituitary-liver) and circadian pathway (retina-hypothalamus). Sharing required the same pair to be active in all required tissue components (**Extended Fig. 7a**; **Methods**). Compared with D1, we detected 252 eGene showing increased tissue pleiotropy along the brain-gut axis at later stages, which were significantly enriched in pathways related to cell communication and phosphorylation, whereas those with increased tissue pleiotropy along the gut-liver and liver-fat axes were enriched in cell adhesion (**Extended Fig. 7b**; **Supplementary Tables** 18). For example, the eQTL rs14169645 of *NOD1* was active only in gut tissues at D1 but was shared in brain-gut axis at both D20 and D40, which encodes a bacterial peptidoglycan sensor implicated in gut-brain communication in mice^53^ (**Fig.** 4b). Along the liver-fat axis, tissue pleiotropy increased for *IGFBP2*, consistent with its reported roles in hepatic triglyceride synthesis and adipogenesis in chickens^54^, but decreased for *ME1*, which encodes a protein that supplies NADPH for fatty acid synthesis^55^. Along the liver-gut axis, tissue pleiotropy increased for *F11R*, encoding the intestinal barrier regulator JAM-A^56^, but decreased for *CLDN15*, which contributes to intestinal sodium homeostasis and glucose absorption^57^ (**Extended Fig. 7c**). These examples illustrate how the tissue sharing of genetic regulatory effects can expand or contract during development across physiologically connected organs.

Finally, we asked whether developmental changes in tissue pleiotropy differed between primary (lead eQTL variant) and secondary regulatory effects (rank ≥2) based on conditional analysis. In total, we obtained 5,817 primary effects and 11,634 secondary effects that were detected in at least one tissue across the three developmental stages. At each stage, secondary signals were located farther from the TSS, had smaller conditional effect sizes and exhibited lower tissue pleiotropy than primary signals (all *P* < 2.2 × 10^-16^; **Supplementary Fig**. 33d). Tissue pleiotropy declined during development for both primary and secondary effects, with a significantly greater decline among secondary signals (**Supplementary Fig**. 33e).

To explore whether cell-type-associated regulatory effects show greater developmental dependence than bulk-tissue effects, we performed exploratory cell-type-interaction eQTL (cieQTL) mapping at each stage using cell-type proportions estimated by deconvolution. We identified 12,320 cieGene associations across stage-tissue-cell-type contexts (**Supplementary Tables** 19-20; **Supplementary Note**). Compared with bulk-tissue *cis*-eQTL, cieQTL were located farther from their target genes’ TSS of their target genes (*P* < 2.2 × 10^-16^), and less frequently shared across stages and tissues, suggesting greater developmental specificity (**Supplementary Fig.** 34). These results indicate that bulk-tissue mapping may unable capture some cell-type-associated developmental effects and motivate further studies using cell-resolved datasets to distinguish regulation across cell types and states.

### Sex differences in developmental regulation and tissue pleiotropy

To characterize sex differences in developmental gene regulation, we applied the same computational framework separately to males and females. This analysis identified 58,151 and 60,887 dreQTL associations in males and females, respectively (**Supplementary Fig.** 35; **Methods**). We next classified sex-biased dreGenes according to differences in gene expression, the detection and identity of lead dreQTL, and the effect sizes of shared regulatory signals between sexes. First, 3,590 dreQTL (3.0%; 1,392, 549, and 1,572 at three stages) showed **Single-sex-expression**, reflecting genes expressed in only one sex (**Fig**. 5a). For example, *HMGCS2* was detectably expressed in the female but not the male retina at D40 (**Fig**. 5b). Given the role of ketogenesis in energy metabolism^58^, this sex-biased expression may reflect differences in retinal metabolic programs between sexes, although its physiological significance remains to be established. Second, the largest category comprised 83,874 dreQTL (70.7%) with **Single-sex-activity**: these genes were expressed in both sexes but had detectable dreQTL in only one sex (**Fig.** 5c). Third, 13,365 dreQTL (11.3%) showed **Independent-eQTL**, in which the lead regulatory variants differed between sexes and were in weak linkage disequilibrium (LD *r*^2^ < 0.2). For example, at D1 in the spleen, the lead dreQTL for *HMGCS2* differed between females (rs735782134) and males (rs14635730), with an LD of only 0.03 between the two variants, suggesting that distinct genetic variants may underlie the regulatory effects in the two sexes (**Fig**. 5d). The dreGenes for which the lead variants showed intermediate LD (0.2 ≤ *r*^2^ ≤ 0.8) were assigned to the **Other** category (13,038; 11.0%).

**Fig. 5.**
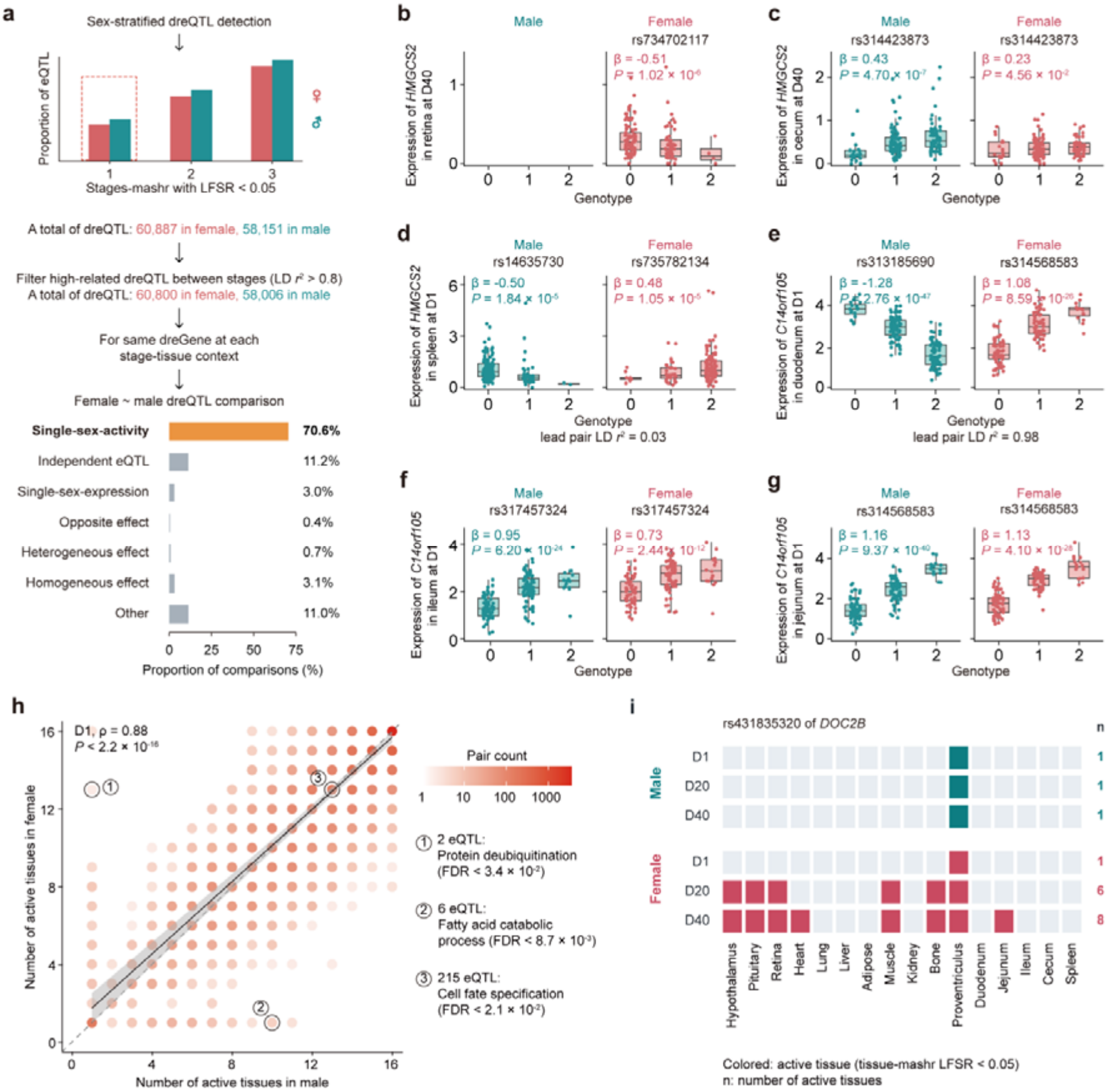
| Dynamic sex differences pattern of regulatory effects. **a**, Pipeline for classifying different tissue-eGene pairs in each tissue. Pipeline for classifying sex-stratified dreQTL. LD means linkage disequilibrium. The left bar plot shows dreQTL pairs count. **b-g**, Example for sex-differences of dreGene pairs, comprising single-sex expression pairs (**b**), single-sex activity dreGene pairs (**c**), independent pairs between sex (**d**), opposite effect dreGene pairs (**e**), heterogeneous effect dreGene pairs (**f**), and homogeneous effect dreGene pairs (**g**), including gene name, lead eQTL, effect (β) and three genotypes in separated sex. Boxes show the interquartile range (IQR), centre lines indicate medians, and whiskers extend to the most extreme values within 1.5 × IQR. Green and red represent males and females respectively. **h**, Comparison of tissue pleiotropy for the same eQTL-eGene pairs between sex at D1. Tissue pleiotropy is defined as the number of tissues in which a pair is active (mashr (v0.2.79), local false sign rate (LFSR) < 0.05). Color intensity indicates the number of pairs at each coordinate. Spearman correlation (ρ) and two-sided *P*-values are shown. Gene Ontology (GO) enrichment results are shown for genes associated with pairs at three selected coordinates per comparison, representing decreased (□), increased (□) or consistently maximal tissue pleiotropy (13 tissues,□). **i**, Examples of lead eQTL-eGene pairs showing a decreasing or stable sex difference in tissue pleiotropy across stages. Colored box indicates the active tissues in females and males, determined using mashr (v0.2.79) separately for each sex and stage (local false sign rate (LFSR) < 0.05). n shows the active tissues across stages.

We further investigated sex differences in the effect sizes of regulatory signals with highly correlated lead variants (LD > 0.8) between sexes. Among these shared signals, 480 (0.40%) showed **Opposite effects**, with the same allele associated with increased expression in one sex but decreased expression in the other. One example was *C14orf105* in the duodenum at D1 (**Fig**. 5e). 858 (0.68%) showed **Heterogeneous effects**, with concordant directions but non-overlapping 95% confidence intervals, as exemplified by the association between rs317457324 and *C14orf105* in the ileum at D1 (**Fig.** 5f). In contrast, 3,738 (3.0%) showed **Homogeneous effects**, with overlapping confidence intervals between sexes. For example, the association between rs314568583 and *C14orf105* in the jejunum at D1 showed a similar effect in both sexes (**Fig**. 5g; **Extended Fig. 8a**). These sex-biased dreQTL were also supported by strong correlations between ASE effect estimates and cis-eQTL effect estimates in respective sex (Spearman’s ρ = 0.54 in female and 0.57 in male) (**Supplementary Fig.** 36a). We next assessed these categories of sex-biased regulatory effects were associated with distinct biological functions. Take duodenum as an example: genes that exhibited sex-biased expression are involved in cell adhesion and repair, cytoskeletal organization, renewal-related regulation, and ion responses in the opposite-effect group (**Supplementary Table** 21). The prevalence of sex-biased developmental regulatory effects varied across developmental stages and tissues. Overall, sex differences were most pronounced at D1, particularly in bone, muscle, and retina, and declined at D20, then increased again at D40, with the later increase most evident in bone, ileum, and jejunum (**Supplementary Table** 22). The largest category was **Single-sex-activity**, particularly at D20, whereas **Single-sex-expression** accounted for a relatively small proportion throughout development. These findings indicate that sex differences in developmental genetic regulation are not captured by differences in gene expression alone.

We next examined whether the extent of tissue sharing of genetic regulatory effects differed between sexes. Across developmental stages, male eGenes generally showed higher tissue pleiotropy than female eGenes (**Fig**. 5h). For example, a *CD3E* eQTL (rs14296885) at D1 was detected in 14 tissues in males but was not detected in females (**Extended Fig. 8b**). At D1, D20, and D40, respectively, 5,783, 5,188, and 5,224 eQTL showed similar tissue pleiotropy between sexes, whereas 2,031, 2,369 and 2,157 showed greater pleiotropy in females and 2,802, 1,909, and 2,038 showed greater pleiotropy in males. Genes with similar tissue pleiotropy between sexes were enriched in GO biological processes including *Fatty acid catabolic process* (FDR = 2.1 × 10^-3^) and *Complement activation* (FDR = 1.0 × 10^-2^). Genes with higher tissue pleiotropy in females were enriched in *Protein deubiquitination*, (FDR = 6.7 × 10^-3^), whereas those with higher tissue pleiotropy in males were enriched in *Cell fate specification* (FDR = 2.1 × 10^-2^) and *Neurotransmitter secretion* (FDR = 1.2 × 10^-3^) (**Extended Fig. 8c**). For example, a *UCHL1* eQTL (rs312800556), promoting the synthesis of estradiol by stabilizing VDAC2, showed female-biased tissue pleiotropy (11 tissues in female and 7 in male) at D20^59^ (**Supplementary Fig**. 36b). These differences suggest that the extent of tissue sharing of genetic regulatory effects varies between sexes and may involve distinct biological processes.

Finally, we investigated how sex differences in tissue pleiotropy changed across development. Among 1,753 lead eQTL-eGene pairs with detectable regulatory effects in at least one tissue in both sexes, 49.7% showed stable tissue pleiotropy across developmental stages, whereas the remainder exhibited different developmental trajectories between sexes (**Supplementary Fig**. 36c). For example, rs14350712 was associated with *DEPDC7* expression across lung, heart, and adipose tissues in both sexes and across all three developmental stages. Conversely, rs431835320 was associated with *DOC2B* expression in the proventriculus in both sexes, while exhibiting broader tissue pleiotropy in females throughout development. Because *DOC2B* is involved in Ca^2+^-dependent exocytosis and insulin secretion^60^, its expanding pleiotropy in females may reflect the sex-dependent maturation of secretory and metabolic functions (**Fig**. 5i). These contrasting trajectories illustrate how the tissue distribution of genetic regulatory effects can diverge between sexes during post-hatch development.

### Tissue- and development-dependent regulatory effects associated with domestication and modern breeding

To investigate the regulatory architecture underlying chicken domestication, we first compared Red Junglefowl (RJF) (*n* = 223) with a combined domestic population comprising our WFB (*n* = 400) and layers (*n* = 400) using genome-wide fixation index (*F*_ST_) scans (**Extended Fig. 9a**; **Supplementary Table** 23). We then divided the genome into *F*_ST_-ranked bins and tested whether tissue-specific eQTL were enriched in the most highly differentiated regions. Bone showed the strongest enrichment, followed by liver and lung, highlighting these tissues as potential targets of regulatory differentiation during domestication (**Extended Fig. 9b**; **Supplementary Fig**. 37a). Across these tissues, dreQTL generally showed greater enrichment than static eQTL. The enrichment of dreQTL was highest at D1, followed by D40 and D20, although the developmental stage showing the strongest enrichment varied among tissues. For example, lung, kidney and proventriculus showed peak enrichment at D1, whereas cecum and bone showed peak enrichment at D20 and D40, respectively (**Extended Fig. 9c**; **Supplementary Fig**. 37b-e). One example was rs325321594, which was associated with stage-dependent *INHBA* expression in lung and showed strong population differentiation (*F*_ST_ = 0.76). This locus has previously been linked to egg production and adaptation^61,62^ (**Extended Fig. 9d**). Sex-biased eQTL were also enriched in highly differentiated regions, with sex-specific signals concentrated in the pituitary and hypothalamus (**Supplementary Fig**. 37f). Together, these results indicate that domestication-associated genomic differentiation is enriched for regulatory variants with tissue-, developmental-stage- and sex-dependent activity.

We next asked whether similar regulatory patterns were associated with modern intensive broiler breeding and whether the implicated tissues differed from those identified during domestication. To identify regions underlying modern broiler breeding, we compared WFB with XJB (n = 280), an indigenous chicken breed, using locus-specific branch length (LSBL) scans with RJF as an outgroup^62^. We integrated these scans with our previously established multi-tissue regulatory atlas in XJB^13^. As observed in the domestication, highly differentiated regions of broiler breeding were also significantly enriched for tissue-specific eQTL. However, the strongest enrichment during modern breeding occurred in the hypothalamus, jejunum, and pituitary (**Supplementary Fig**. 38a), rather than the bone, liver and spleen highlighted in the domestication comparison. Similarly to domestication, dreQTL generally showed stronger enrichment than static eQTL (**Extended Fig. 9e**), and dreQTL enrichment was highest at D1, followed by D40 and D20. Enrichment peaks occurred at D1 in the duodenum and liver, at D20 in the kidney, and at D40 in the ileum (**Supplementary Fig**. 38b-d). Furthermore, sb-eQTL were significantly enriched in modern breeding-associated regions, with male-biased signals particularly enriched in the cecum, muscle and lung, and female-biased signals in the duodenum, adipose tissue and ileum (**Supplementary Fig**. 38e).

we compared the regulatory characteristics of eQTL located in regions associated with long-term domestication and modern breeding. The eQTL in domestication-associated regions showed significantly smaller effect sizes and lower *cis*-h^2^, but higher target-gene expression, than those in modern breeding-associated regions. Their target genes were enriched in the potassium channel complex, whereas genes targeted by eQTL in modern breeding-associated regions were enriched in cytoskeletal motor activity and the myosin complex (**Supplementary Fig**. 39). Collectively, these results suggest that both long-term domestication and modern breeding have involved selection-associated changes in context-dependent regulatory effects, but with distinct tissue and sex-specific patterns.

To further prioritize candidate regulatory variants and their potential target genes, tissues and developmental contexts underlying modern breeding, we further classified the top 1% of differentiated SNPs according to their population frequencies and ancestral states, polarized using RJF as an outgroup (**Fig**. 6a). This analysis identified three variant classes: **Tier 1**, variants segregating in both WFB and XJB; **Tier 2**, variants fixed in WFB but polymorphic in XJB; and **Tier 3**, variants fixed in XJB but polymorphic in WFB. Regulatory variants were significantly enriched across all three tiers (**Fig**. 6b). **Tier 1** contained 2,520 eQTL shared between WFB and XJB, with highly concordant regulatory effects (Pearson’s r = 0.85-0.91) and tissue pleiotropy (Pearson’s r = 0.62-0.75; **Fig**. 6c-d; **Supplementary Fig**. 40). This cross-population consistency supports the use of the XJB regulatory atlas to interpret candidate regulatory effects at variants fixed or nearly fixed in WFB that cannot be tested in WFB population. Among **Tier 2** variants, we identified 746 XJB eQTL corresponding to 90 eGenes. These target genes were significantly enriched in muscle contraction and cytoskeletal organization, while the associated regulatory effects were concentrated in digestive tissues and other tissues along the brain-gut axis (**Fig**. 6e; **Supplementary Fig**. 41). For example, the A allele of rs317241765, associated with increased *APPL2* expression in the proventriculus, was nearly fixed in WFB (frequency = 0.99 in XJB and 0 in WFB). Similarly, the C allele of rs732136840, associated with decreased *LGALS3* expression in the kidney, reached a frequency of 0.93 in XJB but was 0 in WFB (**Fig**. 6f-g). **Tier 3** contained 1,446 WFB eQTL corresponding to 500 eGenes, which were significantly enriched in neural crest cell development and growth regulation (**Supplementary Fig**. 42).

**Fig. 6.**
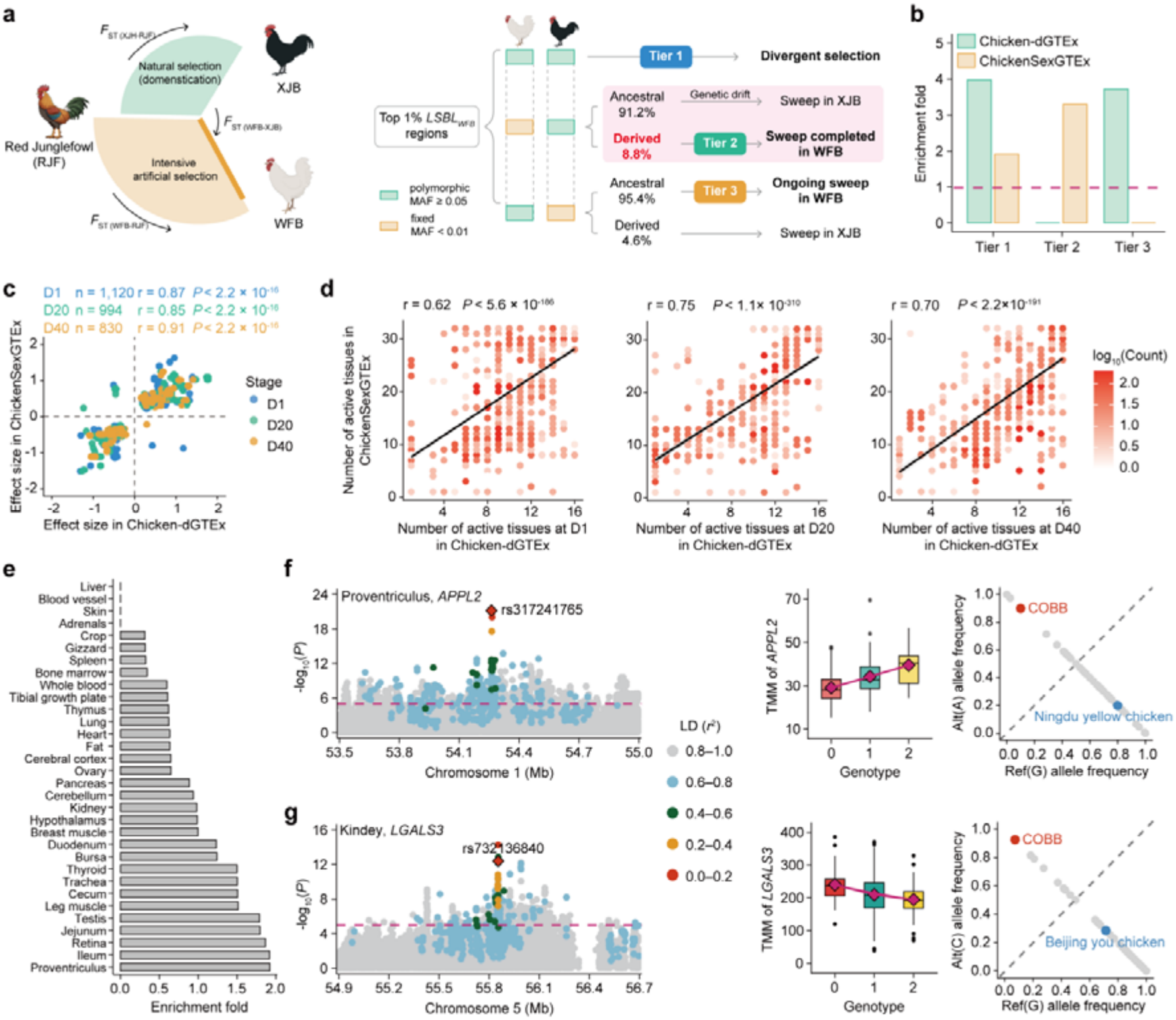
| Functional annotation of genetic variation associated with artificial selection in chickens. **a,** Classification of variants within the top 1% of LSBL_WFB windows using allele frequencies and ancestral/derived states. LSBL_WFB was calculated as (*F*_ST(WFB-XJB)_ + *F*_ST(WFB-RJF)_ − *F*_ST(XJB-RJF)_)/2 in 50-kb sliding windows with a 10-kb step. **b,** Enrichment of fine-mapped eQTL from dGTEx and ChickenSexGTEx (sbGTEx) among **Tier 1-3** variants, relative to random SNP sets sampled from the top 1% LSBL_WFB windows (**Methods**). Missing bars indicate no available variants owing to fixation in the corresponding population. The dashed line indicates no enrichment. **c,** Effect-size concordance of shared **Tier 1** eQTL-eGene pairs between dGTEx and sbGTEx in matched tissues, colored by developmental stage. Sample sizes (*n*) indicate the number of pairs. **d,** Tissue pleiotropy of the same **Tier 1** pairs across 16 dGTEx tissues and 32 sbGTEx tissues, defined as the number of active tissues (mashr (v0.2.79) local false sign rate (LFSR) < 0.05). The black lines and shaded bands indicate linear fits and 95% confidence intervals. Pearson correlation coefficients and two-sided *P*-values are shown in **c,d**. **e,** Enrichment of sbGTEx fine-mapped eQTL among **Tier 2** variants across tissues, using the background described in **b**. **f,g, Tier 2** variants rs317241765 and rs732136840 associated with *APPL2* expression in proventriculus (**f**) and *LGALS3* expression in kidney (**g**), respectively, in sbGTEx. Left, regional association plots. Middle, expression stratified by ALT allele dosage (0, 1 or 2; *n* = 138, 112 and 19 for *APPL2*; 36, 139 and 97 for *LGALS3*). Boxes show the interquartile range (IQR), centre lines indicate medians, and whiskers extend to the most extreme values within 1.5 × IQR. Connected magenta diamonds indicate means. Right, REF and ALT allele frequencies across breeds; each point represents a breed, with selected breeds highlighted.

### Developmental and sex-dependent regulatory effects underlying complex traits

To investigate the contribution of developmental regulatory variation to economically important complex traits, we integrated genome-wide association study (GWAS) results for 60 complex traits (n = 23,123) and 1,496 metabolites (n = 649) with the context-dependent eQTL maps described above. Across these complex and metabolic phenotypes, we identified 38,293 suggestive GWAS loci (**Supplementary Fig**. 43a-f; **Supplementary Table** 25). Compared to static eQTL, dreQTL showed a significantly stronger enrichment for these GWAS signals (Wilcoxon *P* = 1.0 × 10^-3^) (**Supplementary Fig**. 43g), highlighting the important role of developmental regulatory effects in complex-trait variation. We further applied colocalization to prioritize candidate regulatory variants, target genes and biological contexts underlying these associations^63^ (**Supplementary Fig**. 43h-k; **Supplementary Table** 26). Overall, 40 of the 60 complex traits (66.7%) and 855 of the 1,496 metabolites (57.2%) had at least one GWAS signal colocalized with a dreQTL. Among the eQTL classes examined, dreQTL showed the highest colocalization rates with GWAS signals, reaching 33.4% for body weight (**Fig**. 7a). Colocalization of growth-trait loci with dreQTL also varied across tissues, with the highest proportion (27.3%) observed in brain-gut-axis tissues (**Fig**. 7b). For example, rs738749550, associated with weight gain, colocalized with D1-specific dreQTL for *LOC121111351* in the pituitary, duodenum and ileum (**Supplementary Fig**. 44a).

**Fig. 7.**
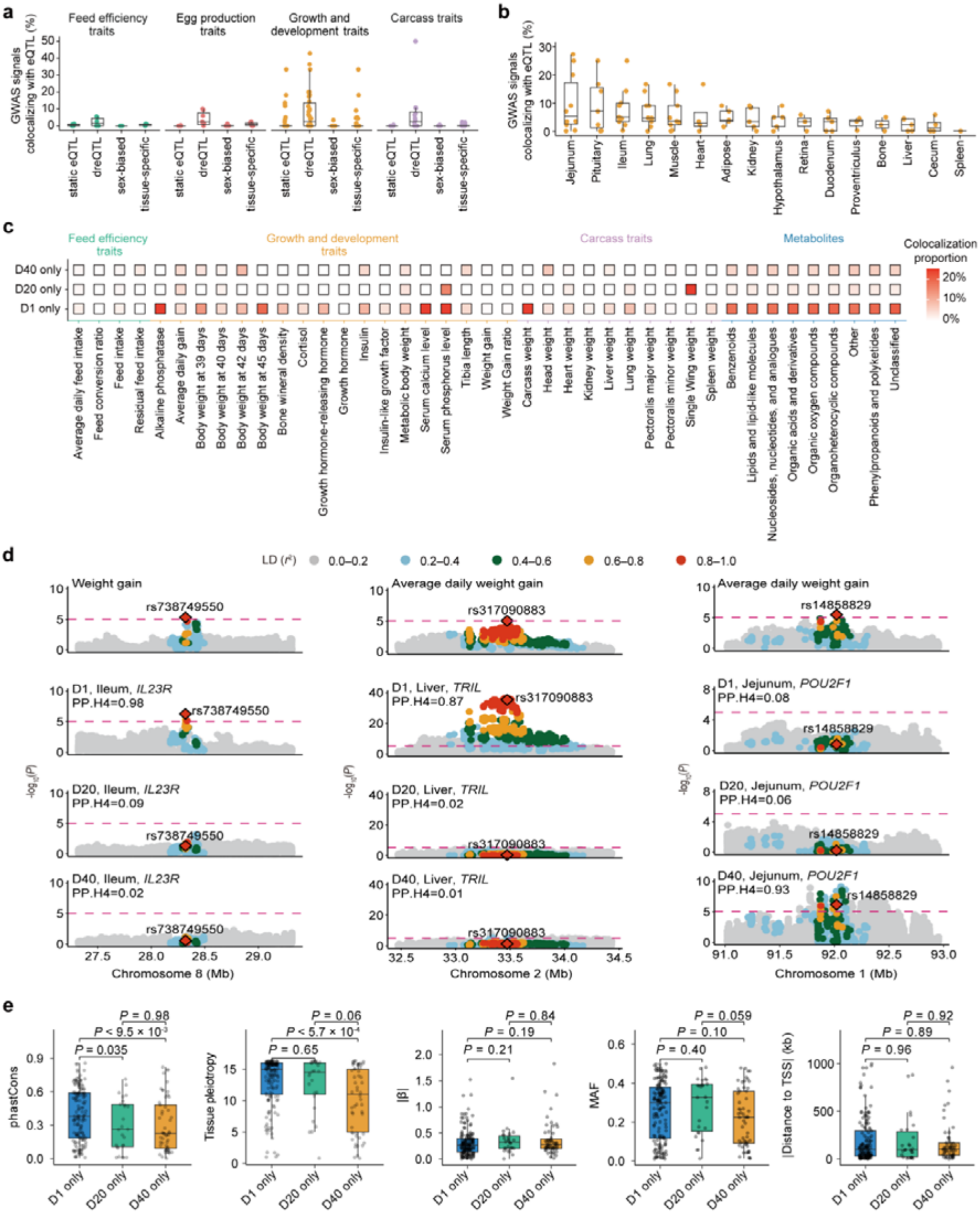
| Colocalization between dreQTL and development-origin GWAS loci. **a,** Proportions of GWAS loci colocalizing with static eQTL, dreQTL, sex-biased eQTL and tissue-specific eQTL across trait categories (**Methods**). Each point represents a trait, with colocalized loci combined across tissues and divided by all tested GWAS loci for that trait. eQTL categories are not mutually exclusive. **b,** Proportions of GWAS loci for growth and developmental traits colocalizing with dreQTL across 16 tissues. Each point represents a trait. In **a,b**, boxes show the interquartile range (IQR), centre lines indicate medians, and whiskers extend to the most extreme values within 1.5 × IQR. **c,** Proportions of later-life trait and metabolite GWAS loci colocalizing with dreQTL exclusively at D1, D20 or D40, after combining results across tissues. Metabolite loci were pooled within each metabolite category. “Only” indicates colocalization at the specified stage but neither of the other two stages; white indicates zero. **d,** Regional association plots illustrating colocalization of growth-trait loci with dreQTL. Weight gain and average daily weight gain were measured from 28 to 42 days of age. Each panel shows GWAS associations followed by eQTL associations at D1, D20 and D40. Variants are colored by linkage disequilibrium (r²) with the highlighted SNP; dashed lines indicate *P* = 1 × 10^-5^. PP.H4 denotes the posterior probability of a shared causal variant, with PP.H4 ≥ 0.8 defining colocalization throughout. **e**, Comparison of genomic features (PhastCons, tissue pleiotropy (measured by number of tissues with local false sign rate (LFSR) < 0.05), effect size, MAF, and distance to TSS) among GWAS-only-colocalized dreGenes at D1, D20, and D40 in panel **c**. Boxes show the interquartile range (IQR), centre lines indicate medians, and whiskers extend to the most extreme values within 1.5 × IQR. Significant *P-*value was assessed by two-sided Wilcoxon rank-sum test.

We next investigated whether loci associated with later-measured production traits were already linked to regulatory effects during early post-hatch development. Among 37,007 GWAS loci for 1,545 traits (2,902 loci for 49 complex traits and 34,108 loci for 1,496 metabolite) measured around D40, including feed efficiency, growth, slaughter traits, and metabolites, 3.5% trait loci and 5.5% metabolites loci (65.3% traits and 50.1% metabolites) colocalized exclusively with D1 dreQTL (**Fig**. 7c). This pattern was particularly evident for weight-gain traits: of 35 colocalization events, 26 involved D1-specific dreQTL, compared with two involving D20 and seven involving D40 signals (**Fig**. 7d; **Supplementary Fig**. 44b-f). For example, rs312992014, associated with body weight at 39 days, colocalized with a D1-specific jejunal dreQTL for *TNS4* (**Extended Fig. 10**; **Supplementary Fig**. 45), which encodes a focal adhesion protein involved in growth-factor signaling and cell proliferation^64,65^. Other examples included rs738749550 associated with *IL23R* expression in the ileum and rs317090883 associated with *TRIL* expression in the liver, both at D1. Moreover, among dreQTL involved in stage-specific colocalizations, those detected exclusively at D1 showed higher sequence conservation and greater tissue pleiotropy than those detected exclusively at D20 or D40 (**Fig**. 7e). Together, these results highlight early developmental regulatory effects as candidate molecular links to later growth and production phenotypes, although the temporal and functional contributions of these effects require further investigation.

Finally, we examined the contribution of sex-dependent regulatory effects to complex-trait variation. Across the trait-associated loci as described above, 2,896 (7.6%) colocalized with sb-eQTL. GWAS loci of carcass traits showed the strongest enrichment for male-biased sb-eQTL at D1 and female-biased sb-eQTL at D40. Similarly, enrichment peaked at D1 and D20 for male- and female-biased sb-eQTL, respectively, for feed efficiency, whereas the corresponding peaks for egg production occurred at D1 in females (**Supplementary Table** 26). For example, the female-biased D1 adipose sb-eQTL (rs314187465) associated with *SMIM12*, and the male-biased D1 duodenal sb-eQTL (rs739851404) associated with *MYOZ3*, both colocalized with GWAS loci of qualified-egg number (**Supplementary Figs.** 46). These findings reveal sex- and development-dependent regulatory contexts associated with production traits.

### Translation of Chicken-dGTEx regulatory maps to human complex traits

To evaluate the cross-species relevance of regulatory insights from Chicken-dGTEx, we mapped chicken eQTL to the human hg38 genome using liftOver^66^. Overall, chicken eQTL showed a substantially higher mapping rate than genome-wide background variants (13.73% versus 7.30%; **Fig**. 8a), indicating that eQTL are preferentially located in genomic regions with evolutionarily conserved sequence between the two species. Mapping rates also differed among eQTL categories: dreQTL (16.9%), tissue-specific eQTL (15.9%) and sex-biased eQTL (sb-eQTL; 14.1%) showed higher mapping rates than static eQTL (13.5%; **Fig**. 8a). Thus, context-dependent regulatory variants, particularly those associated with developmental, tissue-specific or sex-dependent effects, exhibited greater cross-species sequence conservation. We further assessed the predicted functional consequences of the lifted-over variants in the human genome using the AlphaGenome Variant Impact (AVI) score^67^. Across all eQTL categories, lifted-over chicken eQTL variants had significantly higher AVI scores than corresponding MAF/LD-matched random variants (**Fig**. 8b). Together, these results indicate that chicken eQTL preferentially map to human genomic regions with elevated predicted functional impact, supporting the potential cross-species relevance of regulatory variants identified by chicken-dGTEx.

**Fig. 8.**
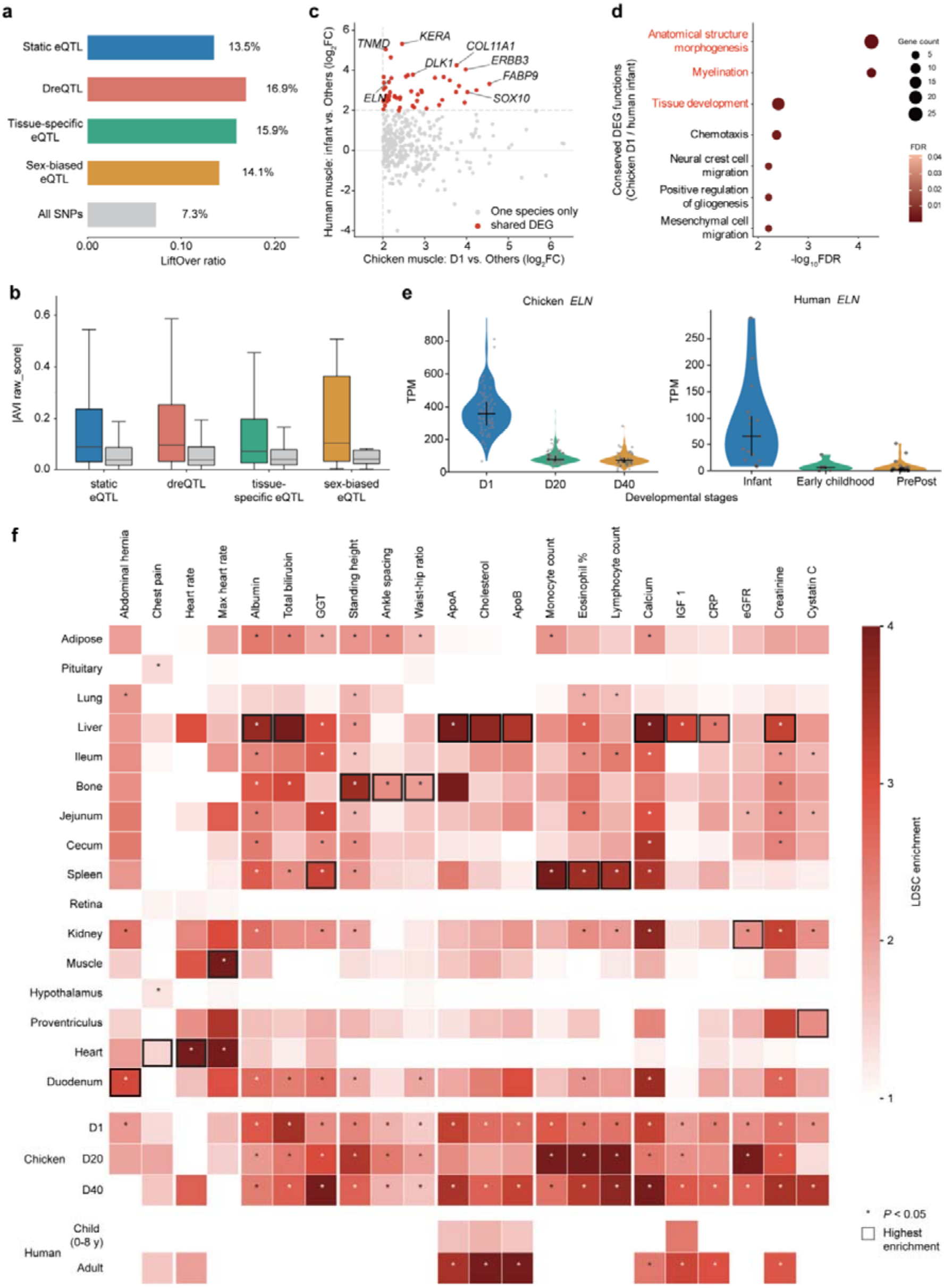
| Cross-species projection of chicken regulatory variants and developmental gene sets onto human traits. **a**, Proportion of chicken eQTL and genome-wide SNPs uniquely mapped to GRCh38 using UCSC liftOver (minMatch = 0.6). Four eQTL classes were considered: static, dynamic (dreQTL), tissue-specific and sex-biased eQTL. **b**, Distribution of absolute AlphaGenome variant-impact (AVI) scores for mapped eQTL across the four classes compared with minor allele frequency (MAF)-matched random control sets sampled from chicken genome-wide SNPs. Control variants were independently lifted to GRCh38 and matched to AVI records by genomic position and alleles. Boxes indicate the median and interquartile range (IQR), with whiskers extending to 1.5 × IQR. **c**, Comparison of gene expression changes between chicken muscle at D1 and human infant muscle, each relative to the remaining developmental stages. Red points indicate genes significantly upregulated in both species (log_2_(fold change) > 2; FDR < 0.05), whereas grey points represent chicken D1-upregulated genes not meeting the human threshold. Dashed lines indicate a log_2_(fold change) of 2. **d**, Gene Ontology (GO) biological-process enrichment of 51 genes upregulated in both chicken D1 and human infant muscle, using 10,603 expressed one-to-one orthologues as background. Point size represents gene count and color indicates Benjamini-Hochberg-adjusted *P*-values. Redundant GO terms were removed. **e**, Expression of *ELN* across chicken developmental stages (D1, D20 and D40) and human skeletal-muscle age groups (infancy, early childhood and pre/post-puberty). Expression is shown as transcripts per million (TPM), with horizontal lines indicating medians and vertical bars indicating IQRs. Human data comprise 48 libraries from 26 donors. **f**, Stratified LD score regression (S-LDSC) heritability enrichment for 22 human traits using chicken tissue-specific and developmental-stage gene annotations and human age-specific heart and liver annotations. Rows represent chicken tissues (upper heatmap), developmental stages (D1, D20 and D40) in the top-ranked tissue, and human childhood and adulthood annotations. Colors indicate enrichment (white, ≤1; dark red, ≥4). Asterisks denote *P* < 0.05, and open squares indicate the tissue with the highest enrichment for each trait. Human annotations are displayed only for traits with concordant developmental enrichment patterns between species.

We next investigated whether developmental gene-expression programs were also conserved between chicken and human. We aligned three chicken developmental stages (D1, D20 and D40) with approximately corresponding stages in the human developmental GTEx dataset (infant, early childhood and pre-post, respectively)^19,68^. In skeletal muscle, genes with upregulated expression at chicken D1 significantly overlapped with those upregulated in human infant muscle, identifying a set of genes with conserved early-development expression patterns (**Fig**. 8c). These genes were significantly enriched for GO terms related to development, including anatomical structure morphogenesis, tissue development and mesenchymal cell migration (**Fig**. 8d). This conservation was also evident at the individual gene level. For example, *ELN*, which encodes elastin, a major extracellular matrix component involved in tissue morphogenesis and vascular smooth-muscle organization^69^, showed a highly concordant developmental expression trajectory in the two species. Its expression was highest in chicken D1 and human infant muscle and declined markedly at later stages (**Fig**. 8e). Consistent with this developmental pattern, genetic disruption of elastin has been associated with defects in arterial development and abnormal smooth muscle proliferation and organization^70,71^. These findings highlight the conservation of selected developmental transcriptional programs between chicken and human despite their substantial evolutionary divergence.

To determine whether chicken tissue-expression annotations could capture the genetic basis of human complex traits and diseases, we performed stratified linkage disequilibrium score regression (S-LDSC) across 22 human complex traits (**Fig**. 8f). Human trait heritability showed enrichment in chicken tissues with biologically relevant relationships to the corresponding phenotypes. For example, resting heart rate was most strongly enriched in heart (enrichment = 4.05, *P* = 1.4 × 10^-2^), albumin in liver (enrichment = 3.70, *P* = 5.7 × 10^-4^), monocyte count in spleen (enrichment = 4.80, *P* = 1.5 × 10^-3^) and standing height in meniscus (enrichment = 3.60, *P* = 7.2 × 10^-5^). These results demonstrate that chicken tissue-expression annotations can identify tissue-relevant enrichment of human trait heritability. We further examined whether the heritability enrichment patterns in chicken varied across developmental stages. For IGF-1, liver enrichment increased progressively from D1 to D40 (enrichment = 2.05, 2.19 and 2.86; *P* = 2.6 × 10^-4^, 1.5 × 10^-2^ and 3.3 × 10^-5^, respectively). Apolipoprotein A showed a similar late-development pattern, with liver enrichment of 3.25 at D1 (*P* = 2.4 × 10^-3^) and 3.48 at D40 (*P* = 9.9 × 10^-6^), compared with 2.26 at D20 (*P* = 5.7 × 10^-2^; **Fig**. 8f).

Finally, we asked whether these developmental patterns were also reflected in human dGTEx annotations^19,68^. Consistent with the chicken findings, liver enrichment for IGF-1 increased from 2.47 in the younger-stage annotation (*P* = 0.23) to 3.14 in the adult annotation (*P* = 1.1 × 10^-2^), while enrichment for apolipoprotein A increased from 1.67 (*P* = 0.51) to 3.49 (*P* = 3.0 × 10^-3^). Among the 11 traits for which heart or liver showed the strongest enrichment in chicken, nine displayed a concordant increase in heritability enrichment from earlier to later developmental stages in both species. Albumin and total bilirubin showed contrasting patterns: enrichment was higher in D1 than D40 chicken liver, whereas the adult-stage liver annotation showed stronger enrichment in humans. Thus, chicken-derived tissue and developmental annotations capture aspects of the genetic architecture of human complex traits, with broadly concordant developmental patterns across species for most of the traits examined.

## Discussion

In summary, Chicken-dGTEx-comprising 14,659 transcriptomes and paired whole-genome sequences from 942 birds across 16 tissues and three postnatal stages-substantially expands existing avian regulatory maps by resolving how genetic variants dynamically shape gene expression across development, sexes, and cellular contexts. Compared to the pilot ChickenGTEx^5^. our resource detects a greater number of independent static cis-eQTL per eGene (1.9 versus 1.1), particularly uncovering secondary regulatory signals characterized by closer proximity to enhancers and narrower tissue pleiotropy. By capturing developmental shifts, we identified 51,572 dreQTL associated with lower heritability, more distal to TSS, and weaker evolutionary constraints. Furthermore, our findings demonstrate that tissue pleiotropy of regulatory effects changes substantially across developmental stages, and that developmental sex differences are predominantly driven by shifts in regulatory effects of genomic variants rather than baseline sex-biased gene expression. Integrating white-feathered broilers under intensive artificial selection with indigenous populations delineated 46.6 Mb of selection-responsive regions, prioritizing 746 functional regulatory loci. Crucially, colocalization analyses revealed that 44.6% of body weight GWAS signals overlap with dreQTL, with the vast majority implicating early regulatory effects at D1 rather than later stages. These results mirror findings in human developmental biology, where early regulatory variation influence adult disorders and complex traits^20,72–74^. underscoring the vital need to decouple the developmental window of regulatory action from the age of phenotypic manifestation. By providing coordinated multi-tissue eQTL mapping across post-hatch stages and sexes under standardized environmental conditions, Chicken-dGTEx serves as a powerful complementary model to human studies, advancing our understanding of the developmental and evolutionary origins of complex traits and diseases.

Despite these advances, several limitations warrant attention and point to crucial directions for future research. First, our population-scale sampling framework was restricted to three early postnatal stages, omitting critical embryonic windows of organogenesis and later aging trajectories; future studies should expand across broader life-history stages. Second, while covering 16 primary tissues related to growth, more comprehensive tissue representation, particularly of the reproductive and neural systems, will be required to capture complete systemic regulatory networks. Third, our single-nucleus atlas lacked population-scale single-cell resolution, necessitating deconvolution methods that introduce estimation uncertainty; future efforts should transition toward direct population-scale single-cell omics to cleanly separate cell-composition dynamics from within-cell gene regulation^75,76^. Fourth, our gene-level analyses did not evaluate splicing, isoform-level dynamics, structural variants (SVs), or multi-omic epigenetic profiles (such as DNA methylation and chromatin accessibility), which can be thoroughly resolved using long-read RNA sequencing, long-read genome sequencing, and high-resolution epigenomic assays^77–79^. Fifth, because our mapping was centered on commercial white-feathered broilers, incorporating diverse indigenous and international breeds is essential to ensure generalizability across broader avian populations. Finally, statistical colocalization and mediation analyses establish correlation rather than direct causation; rigorous experimental validation using CRISPR-Cas9 genome editing, epigenetic perturbation, or functional reporter assays in relevant cell types and developmental stages remains necessary to confirm candidate regulatory mechanisms^80^.

## Methods online

### 1. Ethics

All animal procedures and experimental protocols were approved by the Institutional Animal Care and Use Committee of Institute of Animal Science (IAS), Chinese Academy of Agricultural Sciences (CAAS) (IAS2022-37). Embryos at E15 and E18 and post-hatch birds were killed by manual cervical dislocation performed by a veterinarian, without prior anaesthesia. No pulse was detected before exsanguination and tissue collection.

### 2. Study design

We obtained 2,500 fertilized eggs from random mating among 172 sires and 1,823 dams of the Guangming No. 2 line. Housing conditions, diets and incubation settings are provided in **Supplementary Tables** 1-3. Definitions, measurement ages and units for the 26 recorded phenotypes (growth, feed intake, slaughter body positions, and nutrient digestibility traits) are listed in **Supplementary Table** 4.

### 3. Tissue collection

We randomly selected 1,001 embryos and chickens (472 males and 529 females) across seven developmental stages following these sampling procedures: post-hatch chicks were considered healthy in the absence of overt growth retardation or clinical abnormalities (tachypnea, lameness, diarrhoea), and embryos were excluded if the eggs exhibited absent or degenerated vasculature, blood rings or no embryonic mass. To preserve RNA integrity, tissues were dissected on temperature-controlled workstations at 4 °C, with all procedures completed within a median of 7 min per chick. Samples were rinsed twice in ice-cold PBS, snap-frozen in liquid nitrogen and stored at -80 °C until use. Anatomical sampling sites followed our previous work^13^.

### 4. WGS data and bulk RNA-seq processing

Whole-genome sequencing data were generated for 942 chickens using 150-bp paired-end sequencing (**Supplementary Table** 6). Raw sequencing reads were quality filtered using fastp (v 0.23.2)^81^. Read pairs were removed when at least 50% of the bases with quality scores ≤ Q20. Adapter-contaminated sequences were removed, reads containing at least five ambiguous bases (N) were discarded, and reads shorter than 100 bp after trimming were excluded. Clean reads were aligned to the chicken reference genome assembly GRCg7b using the BWA-MEM algorithm implemented in Sentieon Genomics Tools (v 202308)^82^. The resulting alignments were coordinate-sorted, and PCR duplicate reads were marked. Variant calling was subsequently performed independently for each individual to generate single-sample genomic variant call format (gVCF) files. The files were then jointly genotyped across all individuals using Sentieon to obtain a cohort-level VCF file. SNPs were subjected to hard filtering, and variants were excluded if they met any of the following criteria: QD < 2.0, FS > 60.0, MQ < 40.0, MQRankSum < −12.5, ReadPosRankSum < −8.0, or SOR > 3.0. A total of 14,382,828 SNPs remained after this initial filtering step. Additional genotype quality control was performed using GATK (v 4.3.0)^83^ and VCFtools (v 0.1.17)^84^. Individuals with a genotype missingness > 10% were excluded, and variants were further restricted to biallelic SNPs with genotype missingness ≤ 10% and a minor allele frequency (MAF) ≥ 0.01. The resulting high-quality SNP set was used for downstream population genetic and association analyses.

Raw sequencing reads were trimmed and filtered with fastp v0.23.2 with a Q20 threshold (-q 20). Reads werediscarded with more than 50% low-quality bases (-u 50) or shorter than 75 bp after trimming (-l 75). The resulting clean reads were aligned to the GRCg7b chicken reference genome with STAR (v2.7.10b)^85^ in two-pass mode under default parameters. Samples were retained if they had at least 10 million clean reads, a unique mapping rate above 50% and detectable expression (transcripts per million, TPM ≥ 0.1) for more than 50% of annotated genes. Gene expression was quantified from the aligned BAM files with featureCounts (v2.0.6)^86^ to obtain raw gene-level read counts. Transcript abundance was subsequently normalized and expressed as TPM. For the seven-stage gene expression atlas, all 1,255 bulk RNA-seq samples from 16 tissues passed quality control. For downstream genetic effect partitioning analyses, we retained 14,659 samples from 942 chicks with 16× WGS at three developmental stages (D1, D20 and D40). Per-stage sample sizes ranged from 281 (D20 jejunum) to 320 (D1 retina), and 668 (70.9%) had complete profiles for all 16 tissues. For static eQTL analyses, samples from the same tissue were analysed across D1, D20 and D40, whereas stage-stratified eQTL analyses were performed independently at each stage. Within each tissue, expressed genes with TPM ≥ 0.1 and raw read count ≥ 6 in at least 20% of the samples were retained. Sample exclusions and sample size for each tissue-stage are listed in **Supplementary Table** 7.

### 5. Single-nucleus RNA-seq data processing

Single-nucleus RNA-seq was performed for 86 samples of 6 donors comprising 15 tissues (spleen omitted owing to challenges recovering sufficient viable cells) at three stages (D1, D20, and D40), where donor’s details were listed in **Supplementary Table** 8. For frozen tissues, nuclei were isolated according to standardized protocols. Nuclei number and viability were assessed with an automated cell counter, and nuclear integrity and debris levels were monitored by microscopy. Samples with viability below 85% were treated with the Dead Cell Removal Kit (Miltenyi Biotec), and samples with a nucleation rate below 70% with the Debris Removal Solution (Miltenyi Biotec). The resulting single-nucleus suspensions were used for library construction and sequencing on the 10x Genomics Chromium platform. For each tissue, raw snRNA-seq reads were aligned to the chicken reference genome (GRCg7b) and processed for barcode assignment and unique molecular identifier (UMI) counting with Cell Ranger 7.0.1 (10x Genomics), giving 984,952 nuclei in total with an average mapping rate of 90.55%. Low-quality cells were excluded with ddQCR using default filtering parameters, and cells with more than 10% mitochondrial gene content were removed. Doublets were identified and removed with DoubletFinder 2.0.3^87^ under default parameters. After quality control, 86 snRNA-seq samples were retained, with an average of 1,000 genes detected per cell. Cell types were identified with Seurat^88^. Count matrices from different tissues were merged into a single Seurat object and normalized with LogNormalize. The 2,000 most highly variable genes (HVGs) were selected with FindVariableFeatures in Seurat, the matrix was scaled with ScaleData, and PCA was performed on the HVGs with RunPCA. Harmony was used to integrate cells across tissues and samples. Using the top 50 PCs, a k-nearest neighbour graph (*k* = 20) was built with FindNeighbors, and cells were clustered by the Louvain algorithm at a resolution of 0.5 with FindClusters. Clusters were visualized by uniform manifold approximation and projection (UMAP) with RunUMAP. Cluster-specific (upregulated) marker genes were identified with FindAllMarkers, defined as genes expressed in ≥ 25% of cells in the cluster and significantly higher than in the remaining cells, with log_2_ (fold change) > 0.25 and FDR < 0.01. Each cluster was assigned a cell-type identity on the basis of known marker genes. The same pipeline was applied to each tissue dataset, yielding 861,863 nuclei in total. The deconvolution reference comprised these annotated nuclei from corresponding tissues, where marker genes listed in **Supplementary Table** 8.

### 6. *cis*-eQTL mapping

*Cis*-eQTL mapping was performed with a linear mixed model in OmiGA (v1.0.3)^89^. Variants with a MAF < 0.01, minor allele count (MAC) < 6 or a heterozygosity rate ≥ 0.99 were excluded (--maf-threshold 0.01, --mac-threshold 6, --het-rate-threshold 0.99). For static eQTL mapping, covariates included developmental stage, sex, and suitable phenotypic and genotypic PCs, with the PC selection parameter set to “--dprop-pc-covar 0.001”. High collinear covariates were removed (--rm-collinear-covar 0.95). For stage-stratified eQTL mapping, the same covariates were included, except for developmental stage. The remaining count matrices were normalized by the trimmed mean of M-values (TMM) method, and inverse normal transformation was applied. For *cis*-eQTL mapping, variants located within ± 1 Mb of the transcription start site (TSS) of each gene were tested for association with expression of that gene (--mode cis). Nominal *P*-values were obtained for all variant-gene pairs within the defined *cis*-windows. Gene-level significance was determined by estimating the FDR for the lead variant of each gene, and genes whose lead variant reached FDR < 0.05 were defined as *cis*-eGenes.

### 7. Context-specific *cis*-QTL analysis

To characterize developmental stage-specific regulatory effects, multivariate adaptive shrinkage was applied separately to each of the 16 tissues with mashr (v0.2.79). Within each tissue, the three developmental stages were treated as distinct contexts, enabling the joint modelling of effect sizes while accounting for both shared and stage-specific effects. For each eGene, the lead *cis*-eQTL at each stage was extracted, and its effect size were converted to a Z-score (beta/SE) to allow comparison across stages. Missing Z-scores were assigned a standard error of 1 × 10^6^. Data-driven covariance matrices were then learned from one million randomly selected variant-gene pairs drawn from the nominal association results to capture shared and stage-specific effects across developmental stages. These matrices were combined with canonical covariance matrices representing predefined sharing patterns, including globally shared and stage-specific effects. The fitted model was then applied to the lead *cis*-eQTL to obtain posterior mean Z-score and local false sign rates (LFSR). A *cis*-eQTL was considered active at a given stage if its LFSR was below 0.05. Within each tissue, a variant-gene pair was classified as a dreQTL if LFSR < 0.05 in exactly one stage and LFSR ≥ 0.05 in the other two, with pairwise LD (*r*^2^) < 0.8 between stage-specific lead variants for the same gene. LD was estimated in all 942 individuals.

The similarity of regulatory effects across developmental stages within each tissue was quantified using the pairwise Spearman rank correlations between posterior mean Z-scores for all active *cis*-eQTL across the three stages. Within each tissue, the expression, dreGene status, and lead *cis*-eQTL of each dreGene were further examined in each of the other two stages. Pairwise comparisons distinguished the following three patterns: **expression specificity** denoted expression in only one of two stages (expression followed mapping filters); **activation specificity** denoted expression in both but activity in one (activity required LFSR < 0.05). For dreGenes active in both stages, lead-variant LD defined **independence** (*r*^2^ < 0.2), **Other** (0.2 ≤ *r*^2^ ≤ 0.8). The second category allowed active *cis*-eQTL that did not meet the dreQTL criteria.

The cell-type-genotype interaction tests (cieQTL) were described in **Supplementary Note**. Based on stage-sex-stratified eQTL mapping results, sex-dependent patterns between sex were assigned mutually exclusive classifications: **expression specificity** denoted expression in only one of two stages (expression followed mapping filters); **activation specificity** denoted expression in both but activity in one (activity required LFSR < 0.05). For genes active in both stages, lead-variant LD defined **independence** (*r*^2^ < 0.2), **Other** (0.2 ≤ *r*^2^ ≤ 0.8), or high-LD comparisons (*r*^2^ > 0.8), where high-LD effects were classified as **Opposite** for opposing directions (regardless of CI overlap), or **Heterogeneous**/**Homogeneous** for concordant directions with non-overlapping/overlapping mapping 95% CIs (beta ± 1.96SE), respectively.

### 8. Quantifying tissue pleiotropy of *cis*-eQTL across stages and sex

Tissue pleiotropy was characterized across tissues using mashr (v0.2.79) for static eQTL, stage-stratified eQTL, dreQTL, and sex- and stage-stratified eQTL. For each variant-gene pair, tissue pleiotropy was defined as the number of tissues with LFSR < 0.05, evaluated separately for each of the four eQTL categories. Untested contexts were recorded as missing and excluded from the number of evaluable tissues. The parameters were consistent with those described in the previous section. Tissue similarity was assessed by computing pairwise Spearman correlations of effect sizes among active eQTL.

Seven physiological axes were evaluated: hypothalamus-gut, gut-liver, gut-muscle, cecum-lung, liver-adipose, hypothalamus-pituitary-liver and retina-hypothalamus. Within each axis, sharing required concurrent activity (mashr LFSR < 0.05) of the same variant-gene pair in all required tissues, where gut activity required at least one active intestinal tissue (duodenum, jejunum, ileum or cecum), additionally including the proventriculus for the hypothalamus-gut axis. Sharing was classified as gain (absent at D1 but detected at D20 and/or D40), loss (detected at D1 but absent at D40) or stable (detected at all three stages). Pairs with no sharing or transient loss at D20 were excluded from group summaries and enrichment analyses.

### 9. Sex-stratified dreQTL

eQTL mapping was performed separately for each tissue, stage (D1, D20, and D40) and sex. Within each tissue-stage-sex group, dreQTL were identified using the stage-specific LFSR and LD criteria described above. At the active stage, genes with dreQTL in either sex were assigned mutually exclusive classifications: **sb-expression specificity** denoted expression in one sex (expression followed mapping filters); **sb-activation specificity** denoted expression in both but activity in one (activity required LFSR < 0.05). For genes active in both sexes, lead-variant LD defined **sb-independence** (*r*^2^ < 0.2), **Other** (0.2 ≤ *r*^2^ ≤0.8), or high-LD comparisons (*r*^2^ > 0.8), where high-LD effects were classified as **Opposite** for opposing directions (regardless of CI overlap), or **Heterogeneous**/**Homogeneous** for concordant directions with non-overlapping/overlapping mapping 95% CIs (beta ± 1.96SE), respectively.

### 10. Selective sweep of domestication and artificial selection

To identify genomic regions under lineage-specific selection in broilers, the locus-specific branch length (LSBL) statistic was calculated for three populations: RJF (*n* = 223)^23^, XJB (from ChickenSexGTEx^13^, *n* = 280) and WFB (sequenced in this study, *n* = 942). LSBL was derived from the pairwise fixation index (*F*_ST_) among the WFB, XJB, and RJF (as the ancestral outgroup), and higher values on a given branch indicate greater lineage-specific differentiation^90^. LSBL_WFB was calculated as (*F*_ST (WFB-XJB)_ + *F*_ST (WFB-RJF)_ − *F*_ST (XJB-RJF)_)/2 in 50-kb sliding windows with a 10-kb step in VCFtools (v0.1.17)^84^. We ranked all windows by LSBL_WFB and divided them into deciles of increasing differentiation to capture broiler-lineage-specific signals. Enrichment analyses were then performed in OmiGA (v1.8.8; --permutations 1000, --maf-match 0.02) to test whether eQTL within fine-mapped credible sets were enriched in each decile, and the enrichment fold was calculated for each^89^.

To dissect the allelic outcomes of artificial selection in WFB, we focused on autosomal SNPs in the top 1% of windows ranked by LSBL_WFB, and for every SNP in these windows, the alternate-allele frequency and the corresponding MAF were computed in each population. A locus was defined as near-fixed when MAF < 0.01 in a population and as polymorphic when MAF ≥ 0.05; SNPs with 0.01≤ MAF < 0.05 were left unassigned. On this basis, **Tier 1** comprised SNPs with MAF ≥0.05 in both WFB and XJB. **Tier 2** comprised SNPs with MAF < 0.01 in WFB and MAF ≥0.05 in XJB. **Tier 3** comprised SNPs with MAF ≥ 0.05 in WFB and MAF <0.01 in XJB. For **Tier 2** and **Tier 3** loci, the major allele in RJF was used as a proxy for the ancestral state. Sites with frequency ≥ 0.5 in RJF were taken as ancestral. High-confidence polarization and sensitivity analyses are described in **Supplementary Note.** For each of the three variant groups, enrichment against the corresponding fine-mapped credible sets was assessed in OmiGA v1.8.8, and the enrichment fold was calculated for each. All variants were annotated with SnpEff (v4.3) and assigned to genomic categories to compare their functional distributions across the three groups^91^. Gene Ontology (GO) enrichment analysis of the selected genes was performed with the enrich GO function in clusterProfiler (v4.0)^92^, using org.Gg.eg.db as the annotation reference and a FDR cut-off of 0.05.

### 11. GWAS summary statistics

Genotype imputation: We used 942 whole-genome resequencing samples (in Chicken-dGTEx) as the reference panel to impute the GWAS cohort genotypes using Beagle (v5.4)^93^. Markers with a dosage R-squared (DR^2^) above 0.85 were retained, followed by filtering in PLINK (--geno 0.1, --mind 0.1, --maf 0.01, --hwe 0.00001)^87^.

GWAS cohort sizes, trait definitions, measurement ages and phenotype preprocessing are listed in **Supplementary Table** 25. Associations were tested using GCTA (v1.93.2) mixed linear model, with generation, batch, and the top 3 genotype PCs as fixed effects and a genomic relationship matrix (GRM) to account for population structure^94^. A suggestive threshold of *P* < 5 × 10^-5^ was used to select loci for downstream integration. Independent loci were identified by LD-based clumping in PLINK v1.9 (index SNP *P* < 5 × 10^-5^, LD = 0.1, 100-kb window).

To identify shared variants between GWAS loci and context-specific eQTL, Bayesian colocalization was performed with the coloc.abf function in coloc (v5.2.3)^95^, testing each eGene-GWAS locus pair. The coloc.abf returns posterior probabilities for five mutually exclusive hypotheses: H_0_, no association with either trait; H_1_, association with the GWAS trait only; H_2_, association with expression only; H_3_, association with both, driven by distinct causal variants; and H_4_, association with both, sharing a single causal variant. A pair was considered colocalized when the posterior probability of H_4_ (PP.H4) ≥ 0.8^7^.

### 12. Cross-species mapping of eQTL and variant impact prediction

Chicken eQTL variants were mapped from GRCg7b to GRCh38 using UCSC liftOver with the GRCg7bToHg38 chain (‘-minMatch 0.6’). Variants were represented as 1-bp intervals, and only uniquely mapped 1-bp loci were retained. Mapping was performed separately for static, dynamic (dreQTL), tissue-specific and sex-biased eQTL, as well as the complete set of chicken SNPs. Variants detected in multiple tissues were counted once within each class.

Precomputed AlphaGenome variant impact (AVI) scores were obtained from the AlphaGenome database^96^. Lifted variants were matched to AVI records by genomic position and reference and alternate alleles, with reverse-complementation applied to variants mapped to the negative strand. Only exact allele matches were retained. For each eQTL class, control variants were randomly sampled from the complete chicken SNP set with matched minor allele frequency (MAF) distributions, projected to GRCh38 and evaluated using the same AVI scoring procedure.

## Acknowledgments

We thank all technical and scientific members of the Chicken-dGTEx and Institute of Animal Sciences, Chinese Academy of Agricultural Sciences, who participated sample collection and made the data available. This work was supported by the Key Program of the National Natural Science Foundation of China (32230101; 32402740), China Agriculture Research System of MOF and MARA (CARS-40), and National Key Research and Development Program of China (2024YFF1000103; 2022YFF1000203). We also thank the China Scholarship Council (Grant No. 202403250112, and Grant No. 202503250125) for supporting the authors of this study.

## Author contribution statement

B. An: Writing-Original Draft, Methodology, Investigation, Data Analysis, and Visualization. J. Zheng: conducted molQTL mapping. Z. Yang: conducted WGS data analysis and molQTL mapping. P. Liu: performed GWAS integrative analysis. Z. Li: performed quantification of RNA-seq data. D. Zhu: performed the comparison of GTEx between chickens and mammals. Z. He: participated in single-cell RNA-seq data analysis. X. Zeng: prepared the summary statistics of GWAS. H. Zhang: contributed to the data resources. T. Zhang, D. Liu, F. Ying, and S. Li: provided assistance during the sample collection process. D. Guan, H. Li, M. Gong, B. Lin, Z. Zhang, X. Liu, W. Zheng, Z. Pan, P. Zhao, H. Cui, Q. Wang, L. Liu, Q. Li, M. Zheng, H. Zhou, X. Zhao, J. Wen, and B. Li: contributed to the critical interpretation of analytical results before and during manuscript preparation. D. E. MacHugh and L. Janss: participated in the revision of the article. M. S. Lund and R. P. M. A. Crooijmans: participated in the revision of the article and the interpretation of the results. L. Fang and B. An: Conceptualization, Project Administration, Writing-Original Draft, Writing-Review & Editing. L. Fang, G. Zhao, R. Liu, Y. Hou, and H. Zhang: conceived and designed the project. All authors read, edited, and approved the final manuscript.

## Statistics and reproducibility

No statistical method was used to predetermine sample sizes. Details of data exclusions specific to each analysis are provided in Methods.

## Data, code, and materials availability

The deposited number for the raw sequencing data of whole genome sequence, RNA-seq, and sc/snRNA-seq reported in this paper is CRA054425. All codes are accessible in github: https://github.com/IAS-chicken-breeding-lab/Chicken-Developmental-GTEx-Pipeline-v0. All GWAS and molQTL summary statistics results were available to download at https://chickendgtex.farmgtex.org. The whole genome sequence of Junglefowl in this paper come from PRJCA002606, PRJNA241474, PRJEB30270, PRJDB4092, PRJEB22479, PRJNA552030, PRJNA629908 and PRJNA1021030.

---

**Extended Fig. 1.**
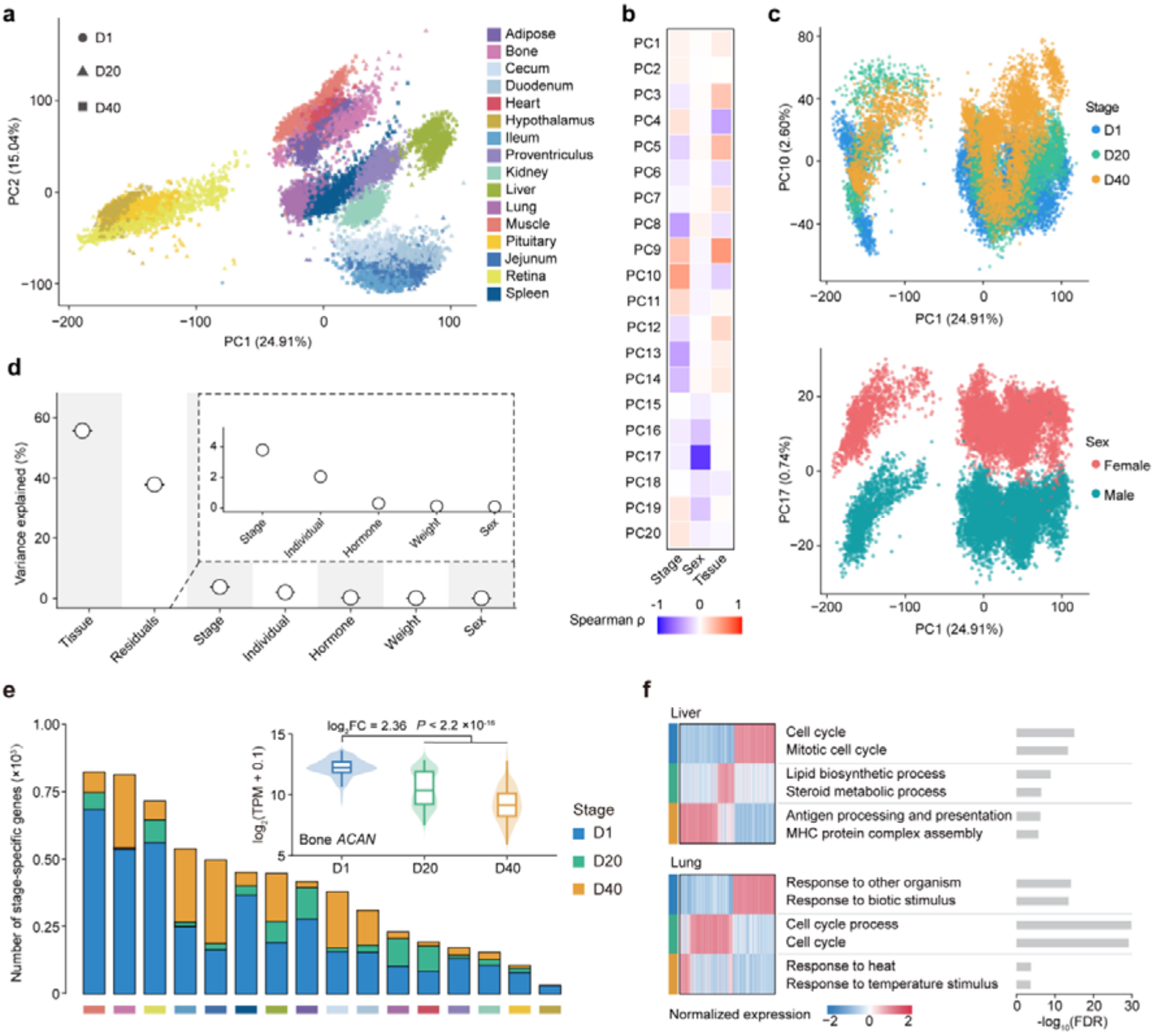
| Gene expression variation across tissues, developmental stages and sexes. **a,** Principal component analysis (PCA) for 14,659 RNA-seq samples of D1, D20, and D40 based on gene expression values (quantified as transcripts per million, TPM). Color indicate tissues and shape indicate stages. **b**, Spearman correlation between the top 20 PCs and sample labels, including tissue, stage and sex. **c**, PC1 versus PC10, the PC most strongly correlated with developmental stage (Spearman’s ρ = 0.494, top). PC1 versus PC17, the PC most strongly correlated with sex (Spearman’s ρ = -0.855, bottom). **d,** Proportions of overall gene expression variance explained by tissue, developmental stage, individual identity, six hormones, body weight and sex, with residual variance shown separately. Points and error bars indicate estimates and 95% confidence intervals. The inset enlarges the contributions of factors other than tissue and residuals. **e**, Number of stage-specific genes across 16 tissues (left) and a stage-specific gene, bone *ACAN* (right). **f**, Heatmap of stage-specific gene expression (left), and enriched Gene Ontology (GO) terms (right).

**Extended Fig. 2.**
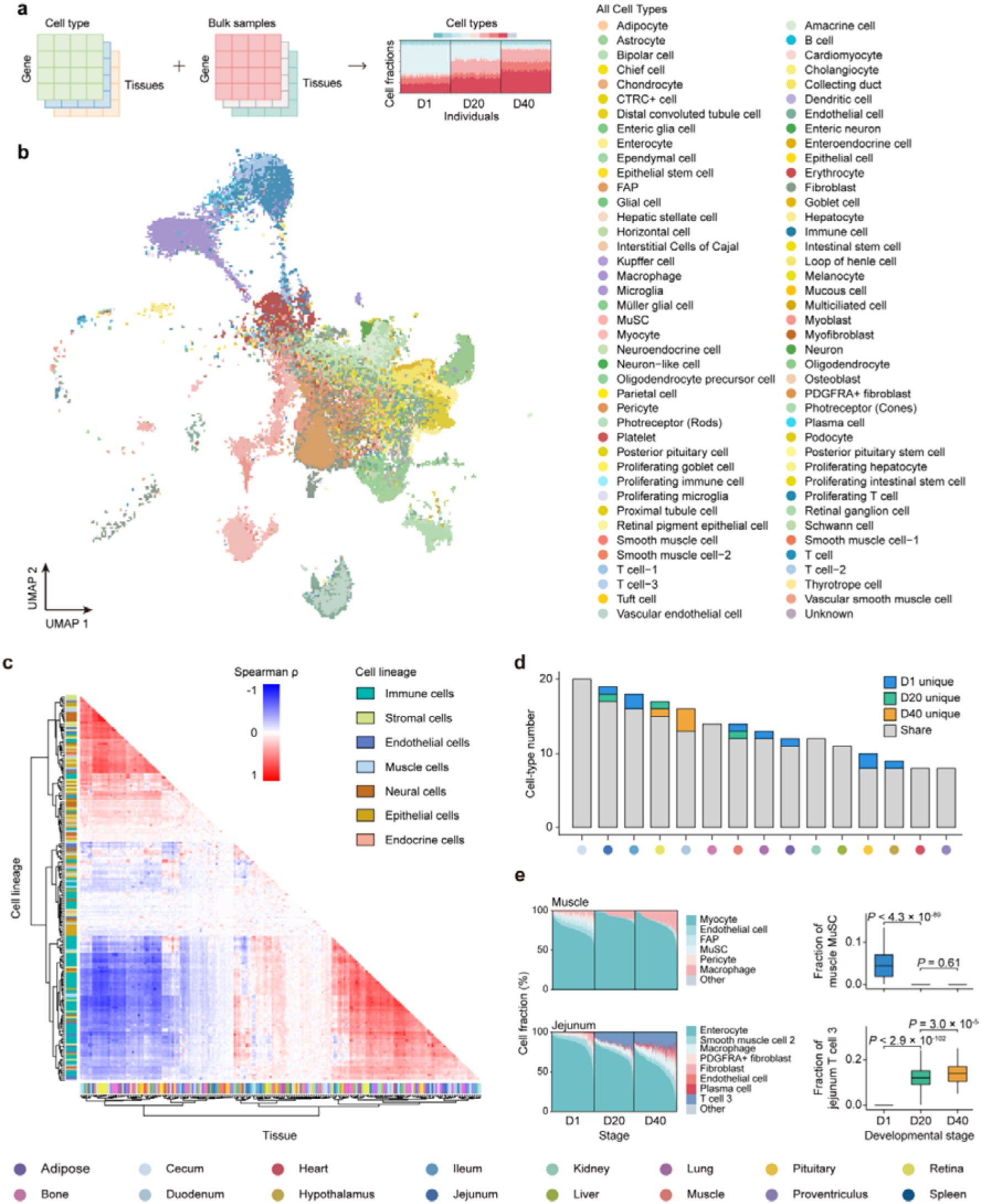
| Cell-type altas in Chicken-dGTEx. **a,** Overview of MuSiC deconvolution of 14,659 bulk RNA-seq samples from D1, D20 and D40 using a unified single-nucleus RNA-seq reference (Methods). **b,** UMAP of 861,863 nuclei from 15 tissues, excluding spleen, across three developmental stages. **c,** Clustering of 84 tissue-cell type pairs based on cell fractions, with annotations indicating cell lineage and tissues. **d**, Numbers of cell types detected by deconvolution exclusively at D1, D20 or D40, or shared across all three stages, in each tissue. Cell types detected at exactly two stages are not shown.Four clusters of developmental trajectories in cell fractions. **e**, Deconvolution-derived proportions of individual cell types across bulk RNA-seq samples at D1, D20 and D40 for muscle and pituitary (left). Cell types with a mean proportion < 1% across all individuals within the same tissue were grouped as Other. Estimated MuSC fractions in muscle and T cell 3 fractions in jejunum at D1, D20 and D40 (n = 320, 305 and 317 per tissue across stages, respectively).

**Extended Fig. 3.**
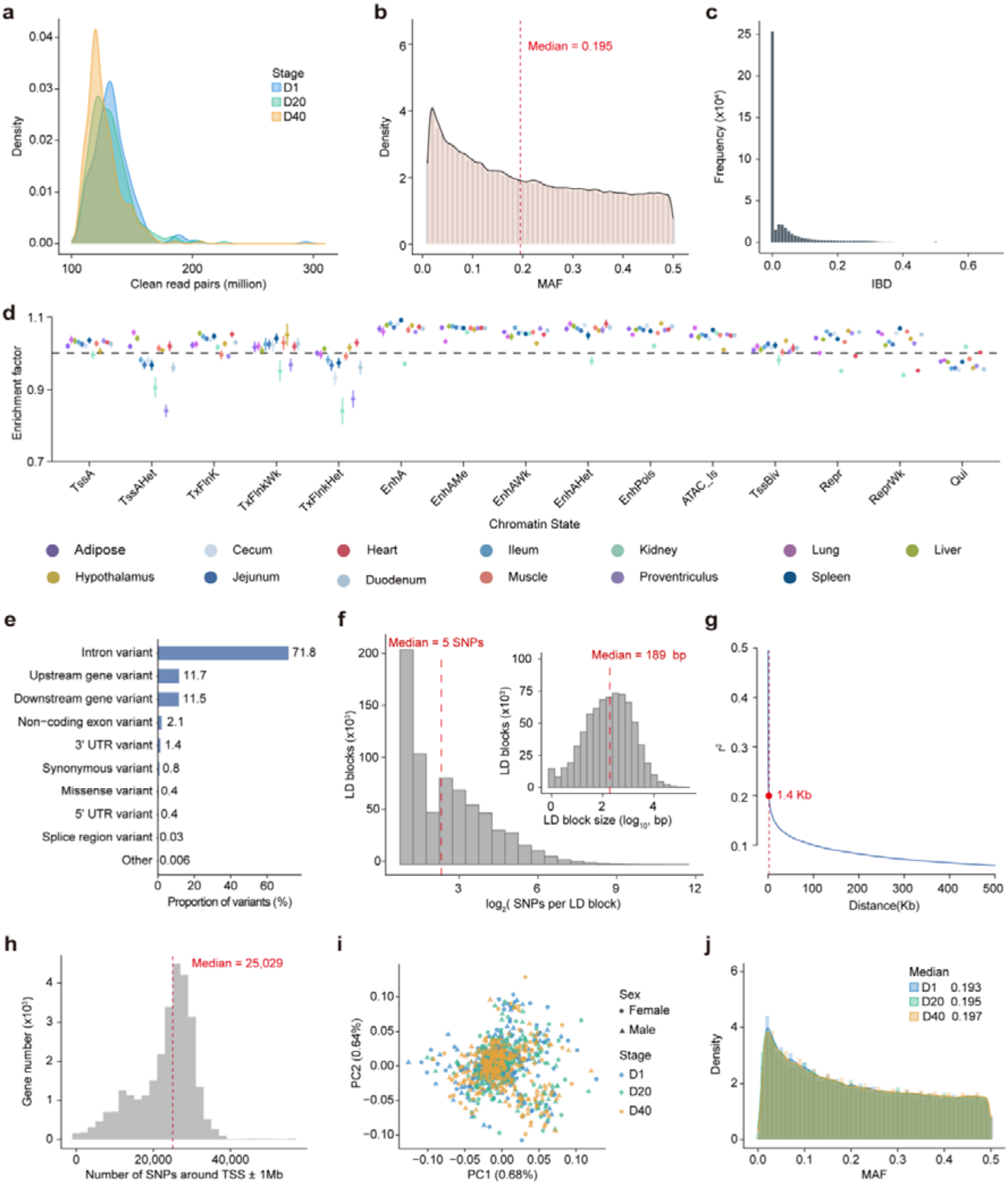
| Genomic variation and population structure of the Chicken-dGTEx cohort. **a,** Distributions of clean whole-genome sequencing read-pair counts per individual across stages. **b,** MAF distribution across the full cohort. **c,** Distribution of pairwise identity-by-descent estimates (IBD) among individuals. **d,** Functional enrichment between SNPs and chromatin states. **e,** Distribution of SNPs across 10 genomic features. **f,** Distributions of SNP counts per LD block and block lengths (inset). **g,** Linkage disequilibrium (LD) decay with physical distance. **h,** Distribution of SNP counts within ±1 Mb of the transcription start site (TSS) of each gene tested for *cis*-eQTL. The dashed line indicates the median of 25,029 SNPs. **i,j**, PCA of 11,762,725 SNP genotypes from 942 individuals (minor allele frequency, MAF > 1%), with individuals colored by developmental stage and shapes indicating sex (**i**). MAF distributions calculated separately at D1, D20 and D40 (**j**). Box plots in panel **a**, **c**, and **e** indicate medians, interquartile ranges (IQR) and whiskers extending to the most extreme values within 1.5 × IQR. FDR-adjusted *P*-values from two-sided Wilcoxon rank-sum tests are shown.

**Extended Fig. 4.**
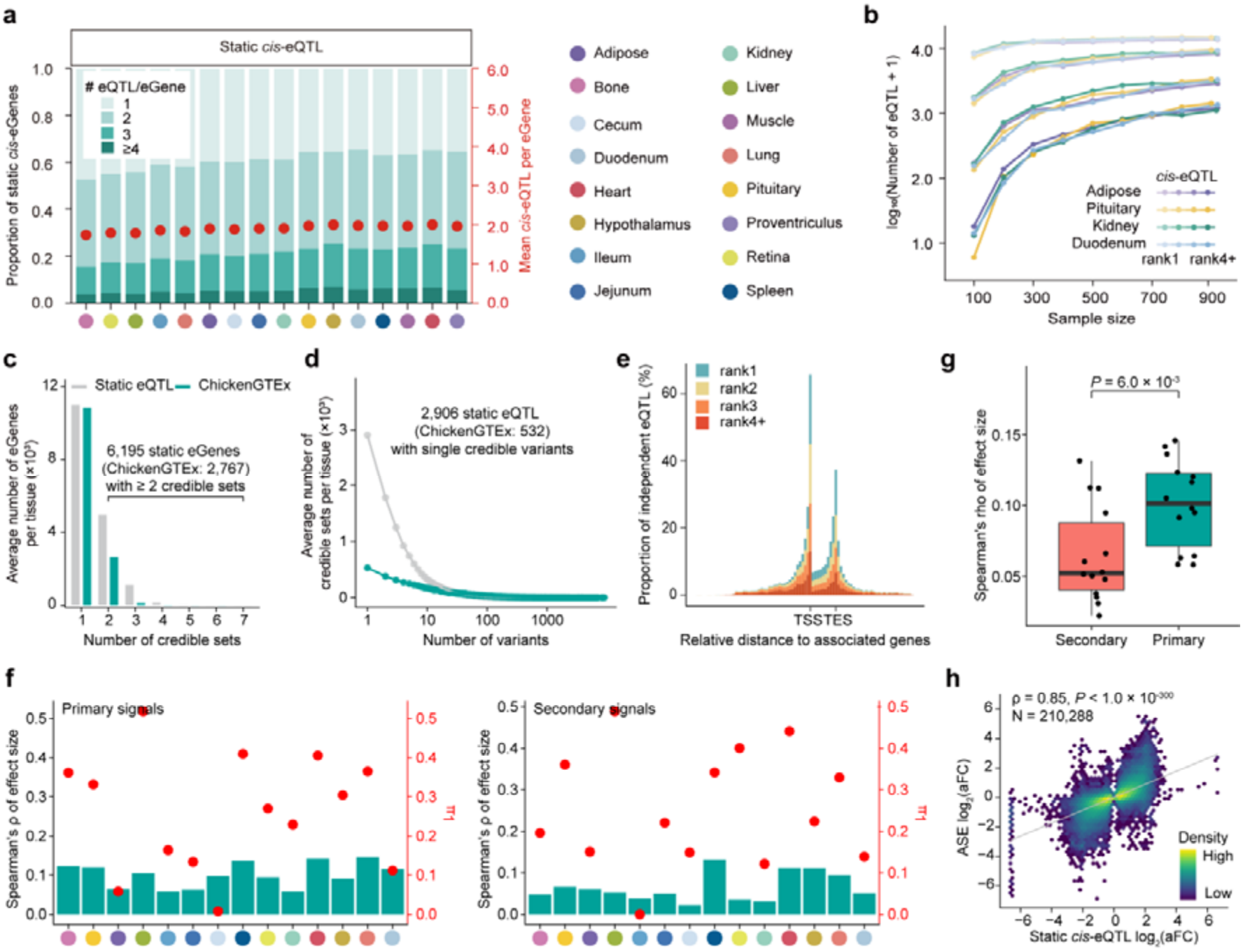
| Discovery and fine-mapping of static eQTL. **a,** Proportions of static *cis*-eGenes with one, two, three or at least four conditionally independent static *cis-*eQTL signals across 16 tissues. Red points indicate the mean number of independent signals per eGene. **b**, Saturation analysis of static *cis*-eQTL detection of adipose, pituitary, kidney, and duodenum. **c,** Mean numbers of eGenes per tissue grouped by the number of SuSiE credible sets for static *cis*-eQTL (**Methods**) and ChickenGTEx. **d,** Mean numbers of credible sets per tissue grouped by the number of constituent variants. Values in **c**,**d** are averaged across 16 tissues for Chicken-dGTEx and 4 tissues for ChickenGTEx. **e**, Distribution of different independent *cis*-eQTL signals associated with the transcription start sites (TSS) and transcription end sites (TES) of relevant genes. **f,g**, Validation of primary (rank1, left) and secondary static *cis*-eQTL (rank≥2, right) between the present study (set as discovery cohort) and ChickenGTEx (set as validation cohort). Replication was evaluated separately for each tissue using the Spearman correlation of effect sizes and the π1 statistic. Comparisons of Spearman correlation of effect sizes in **g** used two-sided Wilcoxon rank-sum tests with FDR correction; adjusted *P*-values are shown. **h**, Spearman’s ρ of effect sizes (aFC in log2 scale) between static *cis*-eQTL and ASE at matched loci in 16 tissues.

**Extended Fig. 5.**
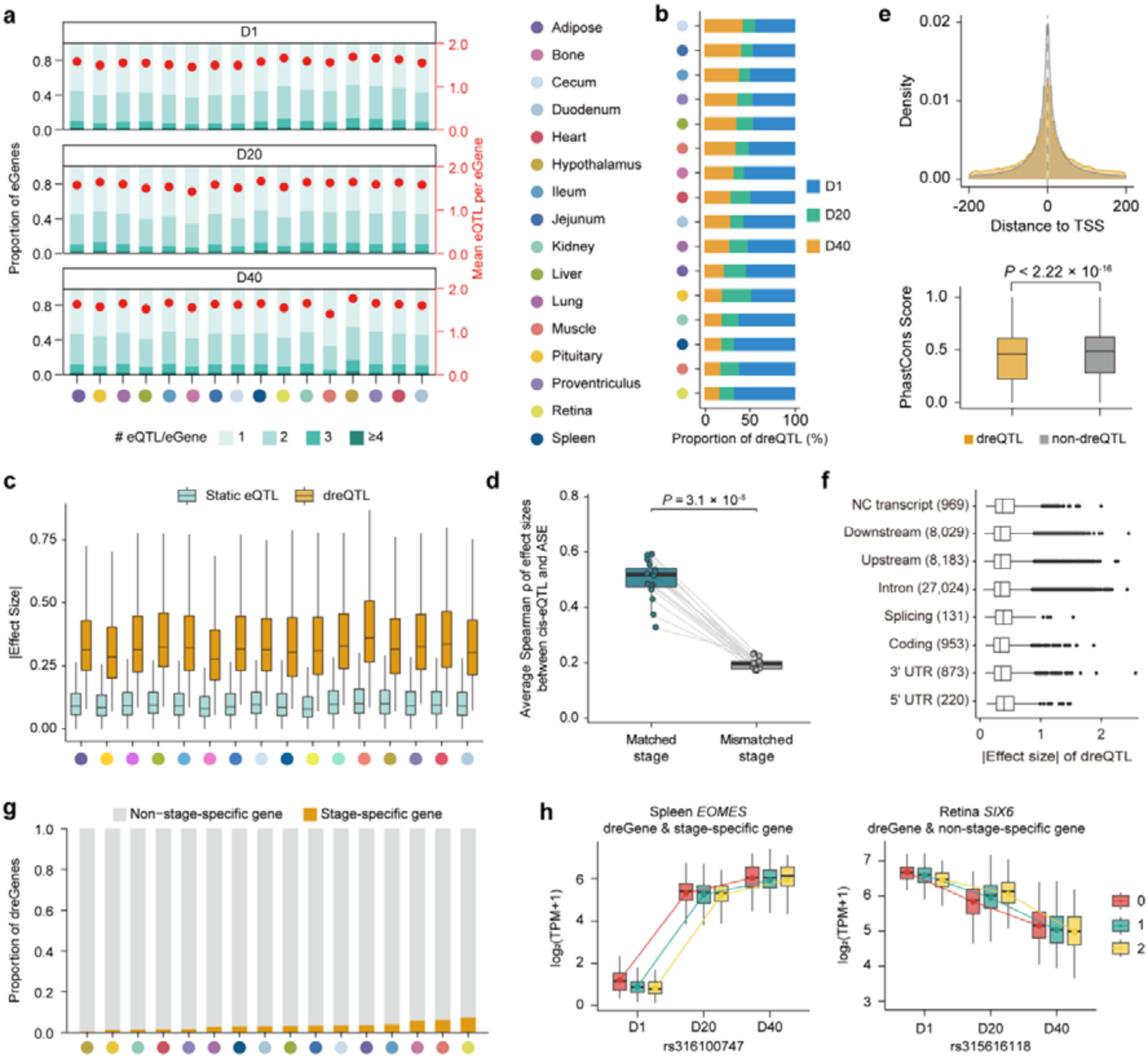
| Characterization of dreQTL. **a,** Proportions of eGenes with one, two, three or at least four conditionally independent *cis*-eQTL signals at D1, D20 and D40 across tissues. Red points indicate the mean number of signals per eGene. **b,** Proportions of dreQTL specific to D1, D20 or D40 among all dreQTL in each tissue. **c**, Mean absolute effect sizes of lead dreQTL in their active stage and static *cis*-eQTL from pooled-stage mapping across tissues. Box plots indicate medians, interquartile ranges (IQR) and whiskers extending to the most extreme values within 1.5 × IQR. **d,** Distributions of distances to target-gene transcription start sites (TSS; left) and eGene PhastCons scores (right) for dreQTL and non-dreQTL. Non-dreQTL comprise lead pairs from stage-specific mapping that did not meet the dreQTL criteria. The *P* value is from a two-sided Wilcoxon rank-sum test. **e,** Box plots show Spearman’s correlations (ρ) between dreQTL effect estimates and ASE estimates from the same developmental stage (matched) or a different stage (mismatched). Centre lines indicate medians, and boxes span the interquartile ranges. Correlation coefficients were compared between groups using a two-sided Wilcoxon rank-sum test. **f,** Annotation class of dreQTL and rank-normalized absolute effect size. The number of dreQTL within an annotation class is listed in parentheses. **g,** Proportions of dreGenes with and without stage-specific expression across tissues (**Methods**). Genes were counted once per tissue across stages. **h,** Expression of *EOMES* in spleen and *SIX6* in retina across stages (sample size; left: 93, 160, and 54 in D1; 86, 153, and 55 D20; 88, 167, and 51 in D40; right: 44, 145 and 131 in D1; 44, 155, and 100 in D20; 45, 161, and 110 in D40). Lines connect genotype-group means. Box plots in **d**,**f,h** show medians, interquartile ranges (IQR) and whiskers extending to the most extreme values within 1.5 × IQR.

**Extended Fig. 6.**
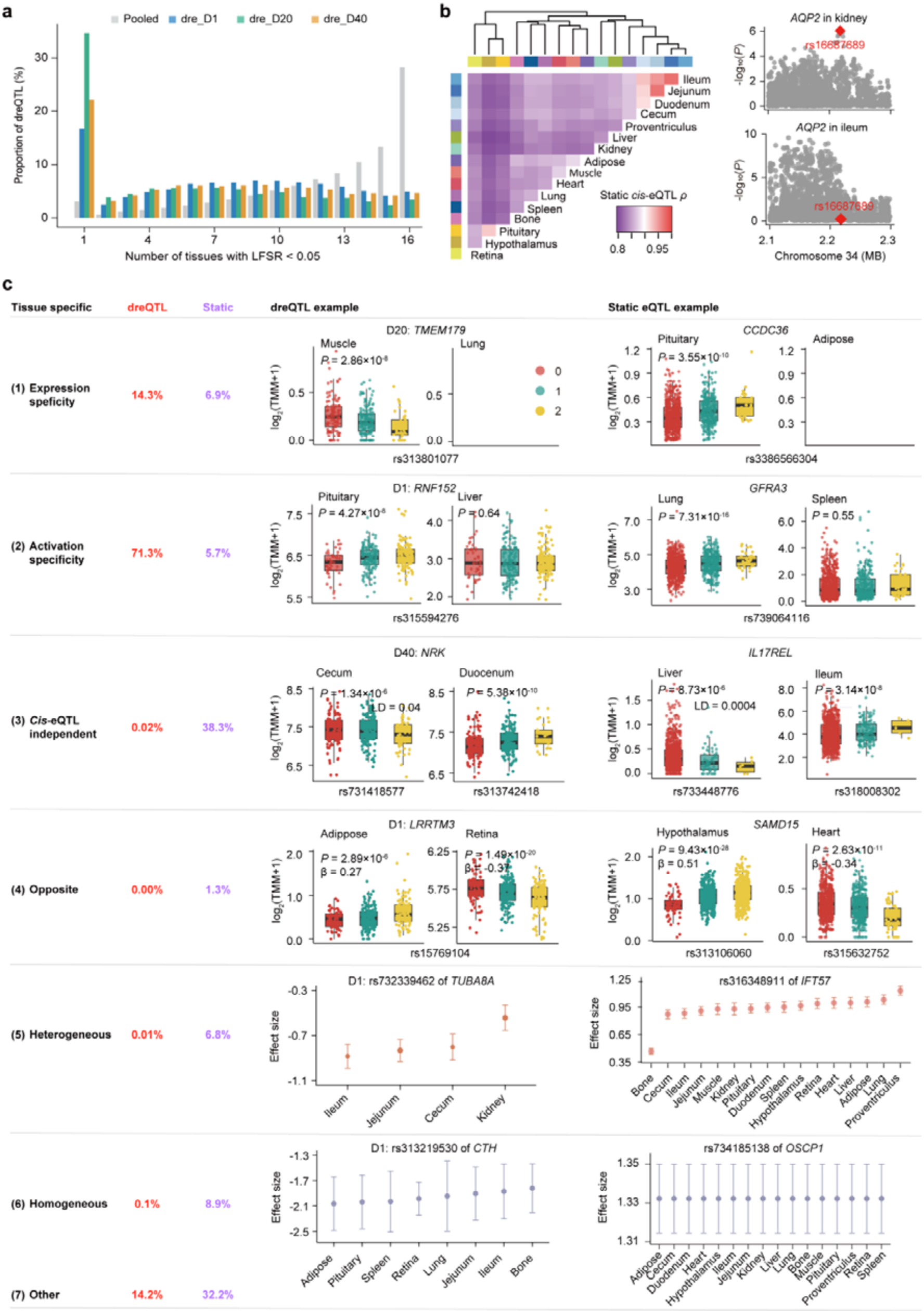
| Tissue pleiotropic regulatory effects. **a,** The overall tissue-sharing pattern of five context-specific eQTL types at local false sign rate (LFSR) < 5% obtained by mashr (v0.2.79). **b,** Heatmap showing pairwise Spearman’s correlation (ρ) of static *cis*-eQTL effect sizes across 16 tissues. Tissues were hierarchically clustered using the complete linkage method based on the maximum distance of ρ. Manhattan plots illustrating examples of tissue-specific static *cis*-eGene (*AQP2* in kidney). The two-sided *P* value of lead SNP was calculated by the linear mixed regression model. **c**, Pipeline for classifying different tissue-eGene pairs of static *cis*-eQTL, including expression-specific tissue-eGene pairs, activation-specific tissue-eGene pairs, eQTL-specific tissue-eGene pairs, effect-opposite tissue-eGene pairs, effect-heterogeneous tissue-eGene pairs, and effect-homogeneous tissue-eGene pairs. The two-sided *P* value of SNPs was calculated by the linear mixed regression model. LD means linkage disequilibrium. Boxes show the interquartile range (IQR), centre lines indicate medians, and whiskers extend to the most extreme values within 1.5 × IQR.

**Extended Fig. 7.**
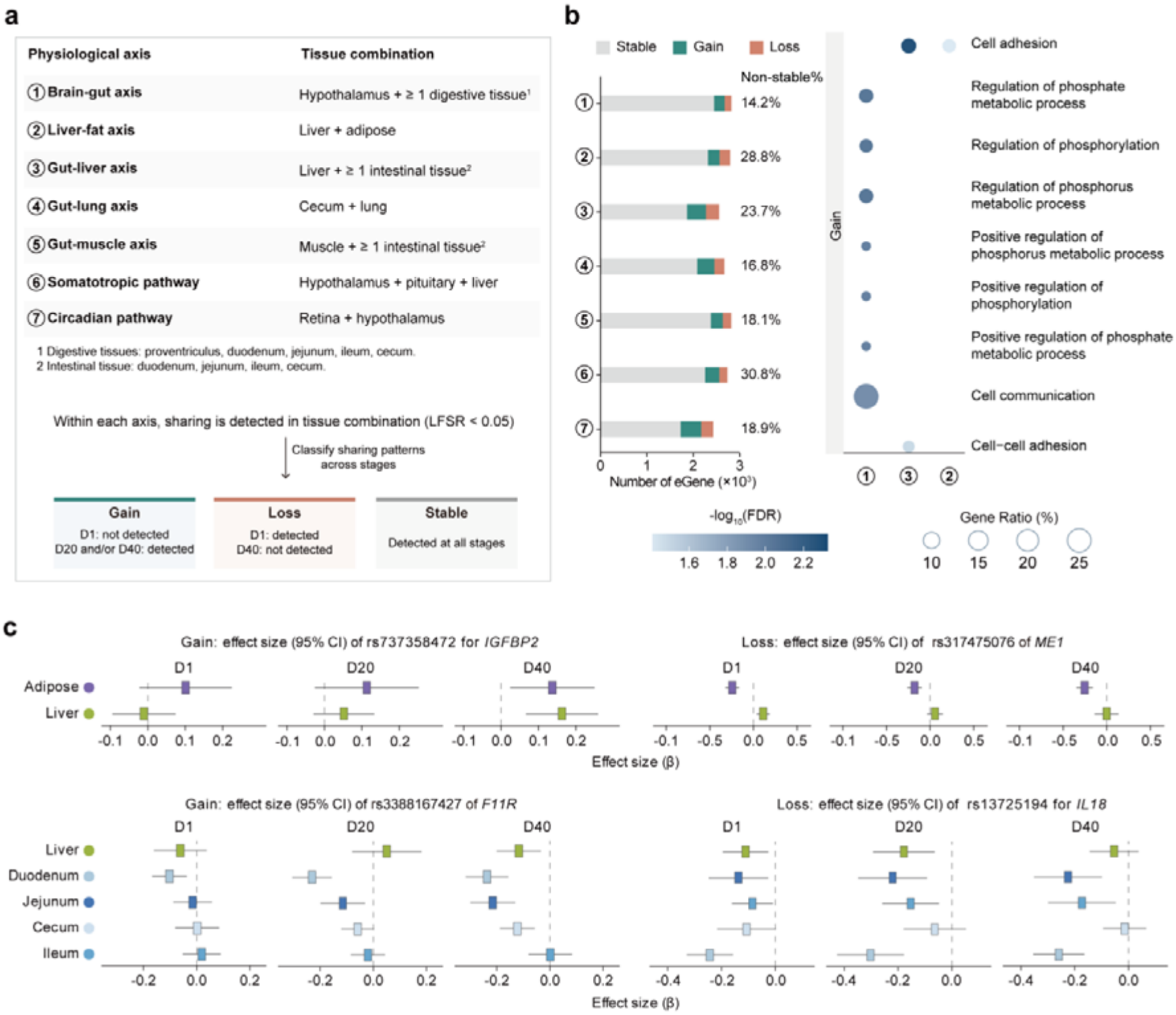
| Dynamic tissue pleiotropic pattern of regulatory effects. **a**, Classification of 4,272 SNP-gene pairs sharing across seven biological axes. The activity defined as tissue-mashr LFSR < 0.05. Tissue combinations required for sharing within each axis at each stage. The digestive tissues in brain-gut axis include proventriculus, duodenum, jejunum, ileum, and cecum. The intestinal tissues in gut-liver axis include duodenum, jejunum, ileum, and cecum. The active gut tissue could differ between stages. Stable, gain and loss groups were retained for axis-wise summaries and enrichment analyses. **b**, The proportion of three groups (stable, gain, and loss) pairs of seven key physiological axes (left). The digital annotation refers to the proportions of changed-tissue-pleiotropy pairs across stages (sum of the gain and loss ratios). GO enrichment of gain group gene of brain-gut axis, gut-liver axis and liver-fat axis (right). **c**, Examples of effect size eQTL effects across tissues of physiological axes. Colored squares represent estimated eQTL effect sizes (β), and horizontal lines indicate 95% confidence intervals. Colors denote tissues, and the vertical gray dashed line line marks β = 0.

**Extended Fig. 8.**
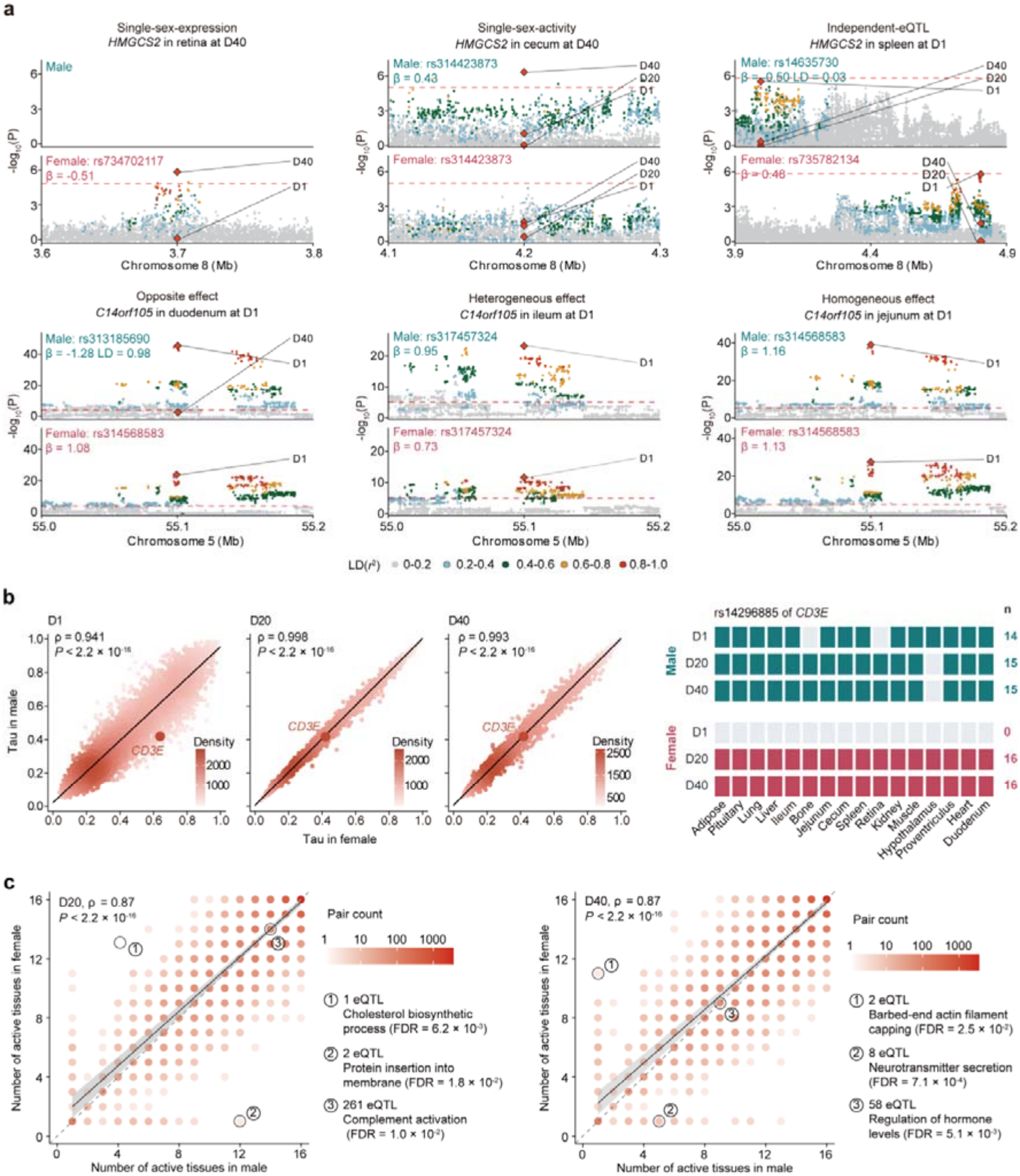
| Characterization of tissue-pleriotropy of sex-stratified dreQTL. **a,** Manhattan plots of sex-biased-expression dreGene, sex-biased-activated dreGene, sex-biased-independent dreGene, effect-opposite dreGene, effect-heterogeneous dreGene, and effect-homogeneous dreGene pairs, including gene name, lead eQTL, effect (β) and three genotypes in separated sex. **b,** Comparison of gene tissue specificity (Tau) between females and males at each stage. Each point represents a gene, colored by point density. *CD3E* is highlighted, where colored boxes indicate the active tissues in females and males, determined using mashr (v0.2.79) separately for each sex and stage (local false sign rate (LFSR) < 0.05), and n shows the active tissues across stages. **c**, Comparison of tissue pleiotropy for the same eQTL-eGene pairs between sex at D20 and D40. Tissue pleiotropy is defined as the number of tissues in which a pair is active (mashr (v0.2.79) local false sign rate (LFSR) < 0.05). Color intensity indicates the number of pairs at each coordinate. Spearman correlation (ρ) and two-sided *P*-values are shown. Gene Ontology enrichment results are shown for genes associated with pairs at three selected coordinates per comparison, representing decreased (□), increased (□) or consistently maximal tissue pleiotropy (□).

**Extended Fig. 9.**
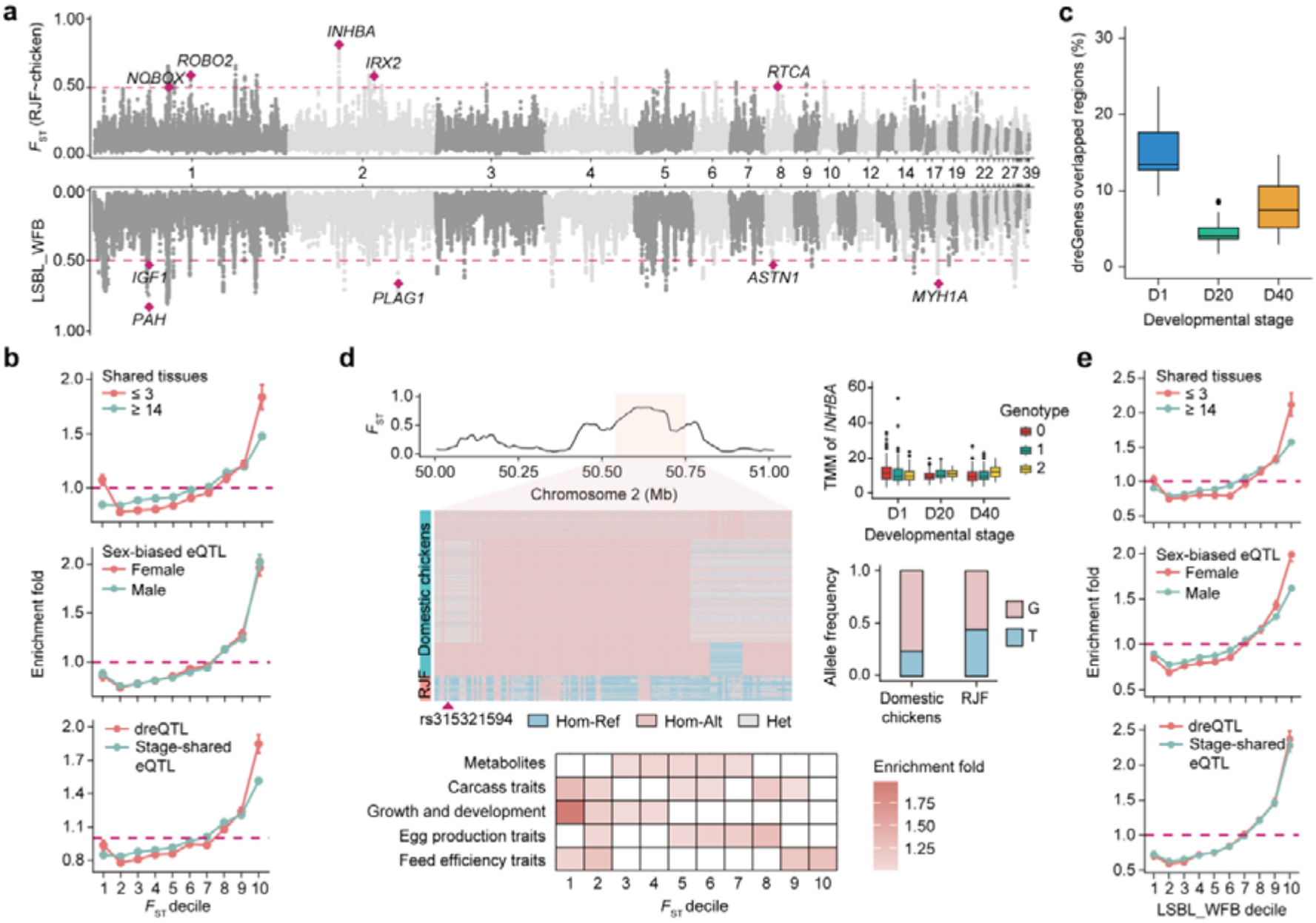
| Functional annotation of domestication and artificial selection associated regions. **a,** Genome-wide window-based *F*_ST_ of domestication (top) and LSBL_WFB of artificial broiler selection (bottom). **b**, Enrichment of eQTL across increasing *F*_ST_ deciles for domestication. Panels compare dreQTL with eQTL active at all three stages, static *cis*-eQTL active in ≥14 or ≤3 tissues (mashr (v0.2.79) local false sign rate (LFSR) < 0.05); and sex-biased eQTL. Error bars indicate 95% CI. **c,** Percentages of dreGenes whose genomic intervals overlap windows in the top (10th) LSBL_WFB decile. Boxes show medians, interquartile ranges (IQR) and whiskers extending to the most extreme values within 1.5 × IQR. **d,** Representative differentiated region containing rs315321594, associated with lung *INHBA* expression. Regional *F*_ST_ profiles highlight the intervals displayed in the genotype matrices, where rows represent individual individual domestic chickens and RJF and columns represent SNPs. Blue, pink and grey indicate homozygous reference, homozygous alternative and heterozygous genotypes, respectively. The triangle marks rs315321594. Box plots show *INHBA* expression (TPM) across developmental stages stratified by alternative allele dosage (0, 1 or 2, respectively, n = 146, 122 and 38 at D1, 122, 141 and 31 at D20, and 113, 160 and 33 at D40). Box plot elements are defined as in **c**. Stacked bars show the frequencies of the G and T alleles at rs315321594 in domestic chickens and RJF. The bottom heatmap shows the fold enrichment of GWAS-associated variants for five trait categories across increasing *F*_ST_ deciles. **e**, Enrichment of eQTL across increasing LSBL_WFB deciles for artificial broiler selection comparisons. Definition of context-specific eQTL is consistent with panel **b**.

**Extended Fig. 10.**
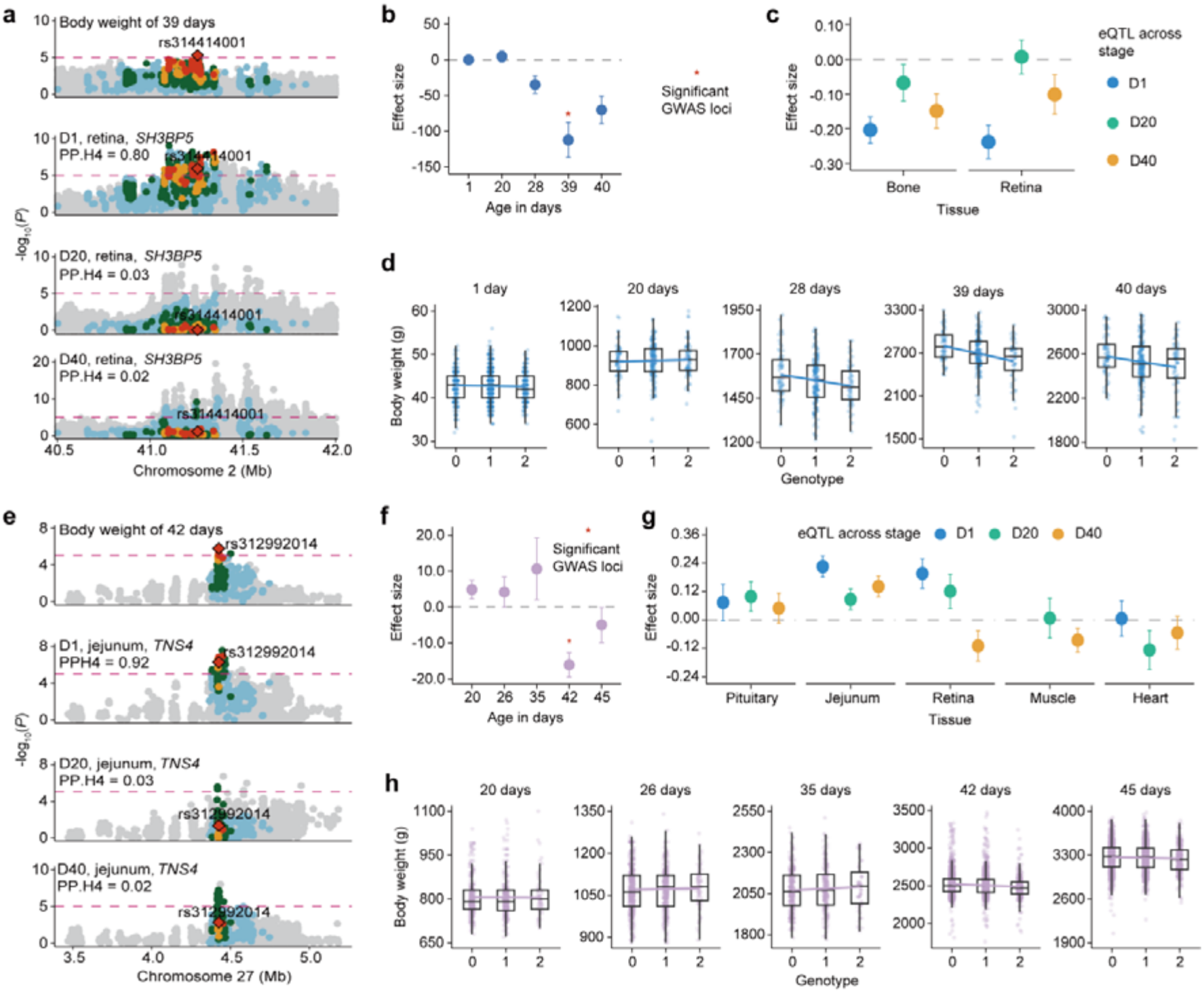
| a,e, Regional association plots showing colocalization of body weight at 39 days with retinal *SH3BP5* expression at D1 (**a**) and body weight at 42 days with jejunal *TNS4* expression at D1 (**e**). Each panel shows GWAS associations followed by eQTL associations at D1, D20 and D40. Variants are colored by linkage disequilibrium (*r*^2^) with the highlighted SNP; dashed lines indicate *P* = 1 × 10^-5^. PP.H4 denotes the posterior probability of a shared causal variant, with PP.H4 ≥ 0.8 defining colocalization. **b,f,** GWAS effect estimates for rs314414001 at 1, 20, 28, 39 and 40 days (**b**) and rs312992014 at 20, 26, 35, 42 and 45 days (**f**). Asterisks indicate *P* < 1 × 10^-5^. **c,g,** eQTL effect estimates for rs314414001 on *SH3BP5* expression in meniscus and retina (**c**) and rs312992014 on *TNS4* expression in pituitary, jejunum, retina, muscle and heart (**g**) at D1, D20 and D40. Points and error bars in **b,c,f,g** show β ± SE. **d,h,** Body-weight distributions stratified by ALT allele dosage (0, 1 or 2) at rs314414001 (**d**) and rs312992014 (**h**). Centre lines indicate medians, boxes span the interquartile range (IQR), and whiskers extend to the most extreme values within 1.5 × IQR. Sample sizes for genotypes 0/1/2 are 198/497/202, 70/169/66, 55/170/65, 50/163/61 and 62/186/69 at the respective ages in **d**, and 267/266/59, 442/342/75, 296/223/60, 1,663/1,557/347 and 1,556/1,516/340 in **h**. Lines connect genotype-group means.

